# Social pain cues drive opposing influences on nociceptive and evaluative brain systems

**DOI:** 10.64898/2026.12.22.776277

**Authors:** Heejung Jung, Aryan Yazdanpanah, Luke J. Chang, Isabel Neumann, Patrick Sadil, Martin A. Lindquist, Alireza Soltani, Tor D. Wager

## Abstract

Expectations influence pain and other feelings, but the extent to which they shape the construction of experience in neural processing hierarchies remains unclear. Most evidence for expectancy effects on perceptual processes linked to pain comes from placebo paradigms in which cue–outcome associations are classically conditioned before testing, obscuring the effects of informational cues and how they shape the learning processes that generate and update expectations. Here, we use fMRI to investigate the effects of unconditioned informational cues on four types of pain-related processes: (1) nociception-encoding regions and neuromarkers, indexed by the Neurologic Pain Signature (NPS); (2) autonomic responses; (3) neuromarkers encoding evaluative influence, indexed by the Stimulus Intensity Independent Pain Signature (SIIPS); and (4) subjective pain reports. Participants (*N* = 97) received painful thermal stimuli preceded by minimal social cues framed as other participants’ reports, signaling low or high pain. Subjective pain reports, skin conductance and SIIPS were all influenced towards expectations (“assimilation”). However, NPS positive-weight subcomponents and nociception-encoding regions—including dorsal posterior insula and somatosensory cortex—were influenced in the opposite direction (“contrastive”) and correlated with trial-by-trial prediction errors based on a reinforcement learning model. These findings suggest separability of perception- and evaluation-related brain processes and challenge theories that posit strong predictive regulation of sensory processes.

## Introduction

Expectations shape experience and behavior across facets of life, from personal decisions to social interactions to health. They are central to predictive processing theories^1^, in which perception and action are driven by the brain’s predictions, rather than the stimuli themselves^1–3^. This aligns with the broader view that the brain’s internal dynamics, rather than the external input, are the primary drivers of its own activity^4^. However, such theories do not specify which neural, behavioral, and physiological measures are influenced by predictions, or in which direction. Brain processes, and the experiences and behaviors arising from them, are often assumed to assimilate to predicted values, i.e., they are biased towards expectations^5^. In placebo research, for example, experiences of pain, itch, and perceived effort—and sometimes neural, autonomic, endocrine, and immune measures—shift towards expected values^6–9^. Simple Bayesian models of perception produce assimilation: Prior expectations are integrated with sensory evidence, and the resulting posterior distribution is identified with pain^10–13^. In short, you get the pain you expect^14^. In some studies, activity in pain-related regions of the brain and spinal cord assimilates to expected values as well^15–18^. Visual and auditory perception behave similarly^19,20^.

While experience assimilates strongly to predicted values across many studies, many neural and autonomic variables behave like prediction errors (PEs)—contrastive responses that encode deviations from expectations. Predictive processing theories propose that sensory signals are themselves PEs, providing efficient coding of new sensory information^1–3^. Whereas some earlier studies emphasized expectation-consistent activity, i.e. assimilation, in early sensory areas^21–23^, recent work finds that sensory cortex responds more strongly to unexpected than to expected input^24–26^. Pain may follow the same pattern. Rather than simply assimilating to placebo-induced expectations, activity in nociceptive regions and nociception-tracking neuromarkers display a range of effects: some studies do assimilate^27^ while others do not^28–30^ or show PE-like “contrastive” effects^28,31,32^. A key variable may be classical conditioning, which could create associations between context cues and low level nociceptive processes. Most placebo studies also involve classical conditioning, which produces a stronger assimilative effect in pain-related regions than suggestion alone^33^. The literature thus leaves open a fundamental question: what effects do informational suggestions have, without conditioning, on the neural and autonomic processes underlying pain? Placebo effects are often reduced in popular media to “positive suggestion”, but suggestions of low pain could backfire, increasing nociceptive responses even as they reduce reported pain through influences at higher levels of evaluation and decision making.

There are several reasons to expect contrastive effects of suggestion on early nociceptive processes. First, PEs are a crucial driver of learning^34,35^ and assimilation at early stages would short-circuit it, preventing adaptive learning. If perception simply mirrored expectations (i.e., strong assimilation/Bayesian integration), PEs would vanish, and the brain could not update its model of the world. In an extreme case, we would end up hallucinating whatever we expect. (In fact, some studies have found correlations between placebo effects and psychosis^36^). Second, an older literature on the predictive regulation of physiology—what is today known as allostasis^37^—emphasizes the value of predictive sensory cues in actively preparing responses that counteract predicted physiological disruptions to homeostasis^38^. Such conditioned responses often contrast with the predicted state rather than assimilating to it: Pain cues elicit anti-nociceptive opioid release^39^, food cues elicit insulin release that lowers blood glucose^40,41^, and drug cues elicit responses that counteract the drug and increase tolerance^42^. By the same logic, predicting low pain may fail to recruit preparatory anti-nociceptive responses, leaving nociceptive systems more reactive to noxious input. Third, previous studies have found null effects or contrastive responses in pain-related regions^30^, in contrast with assimilation effects in neural markers associated with value-based decision making^27,28^: Sensory processes may code prediction errors, while decision-making systems integrate sensory and cognitive forms of value (e.g. see ref. 43), and thus assimilate.

Here, we investigated the effects of informational social cues without conditioning on painful stimulus-evoked responses at four levels of analysis: 1) early nociceptive regions and neuromarkers, 2) autonomic responses, 3) neuromarkers of evaluative influences of pain, and 4) pain report. We asked how cue-outcome associations form when no conditioning is given, rather than how responses look after conditioning is complete. In addition, we focused on informational suggestions rather than classical conditioning with noxious unconditioned stimuli, which can condition brain and physiological responses at multiple levels. We used social cues depicting the pain ratings of previous participants. Cues were never paired with noxious stimuli in a conditioning phase, but prior work shows they induce robust assimilation in expectations and pain reports^44–46^. Each cue level (low or high) was crossed with three levels of stimulus intensity, isolating expectancy effects from prior conditioning. Nociceptive responses were measured with the Neurologic Pain Signature (NPS^47^), which tracks nociceptive intensity and pain across stimulus types, task variants, body sites, and populations^29,48^, alongside a priori regions of interest (ROIs) in the nociceptive pathway, which include dorsal posterior insula, primary somatosensory cortex, and thalamic nuclei. Autonomic responses were probed with stimulus-evoked skin conductance (SCR). Evaluative responses were probed with the Stimulus Intensity Independent Pain Signature (SIIPS^27^), a neuromarker trained to capture subjective pain reports, over and beyond stimulus intensity, which mediates effects of predictive cues and perceived control and assimilates to placebo-induced expectations. SIIPS includes valuation-related regions, i.e., vmPFC and NAcc, implicated in placebo analgesia^9,16,49^ and chronification of pain^50^. Testing a small set of validated neuromarkers enhances sensitivity and construct validity^29,48^, reduces the number of comparisons^51^, and increases statistical power and interpretability^52^. Exploratory whole-brain mediation analysis^6,53^ complemented a priori tests and identified additional regions jointly associated with predictive cue effects and trial-by-trial pain.

## Results

### Subjective pain reports assimilate to predicted intensity

In a 2 cue (high/low) x 3 stimulus intensity (high/medium/low) design, identical temperatures were subjectively rated as more painful after high cues than low cues (mean of participant means *M* = 68.08 vs. 60.01; *β*_cue_ (*SE*) = 8.13 (0.98), 95% CI [6.18, 10.08], *t*(91.3) = 8.28, *p* < .001; *N* = 97; Figure 1c). In addition, as expected, pain ratings increased for higher temperatures (*β*_stimlinear_ = 29.55 (1.43), 95% CI [26.70, 32.40], *t*(96.6) = 20.59, *p* < .001; Figure 1c). As for the cue×stimulus-intensity interaction effect, the cue effect was smaller for medium than at low and high intensities, though the effect was small compared to the main effects of cue and stimulus intensity (*F*(2, 4797.1) = 4.66, *p* = .010). A multi-level mediation analysis on the cue → expectation rating → pain relationship indicated that expectation ratings were a significant, complete mediator of subjective pain reports (Path *ab* = 2.96 (0.33), *Z* = 3.91, *p* < .001; direct effect Path *c’* = 0.13 (0.34), *Z* = 0.39, *p* = .699; *N* = 95 with at least 10 usable trials), replicating results from previous studies^46,54^. This strong relationship between cue-based predictions and expected intensity ratings establishes a strong link with consciously accessible expectations.

**Figure 1.**
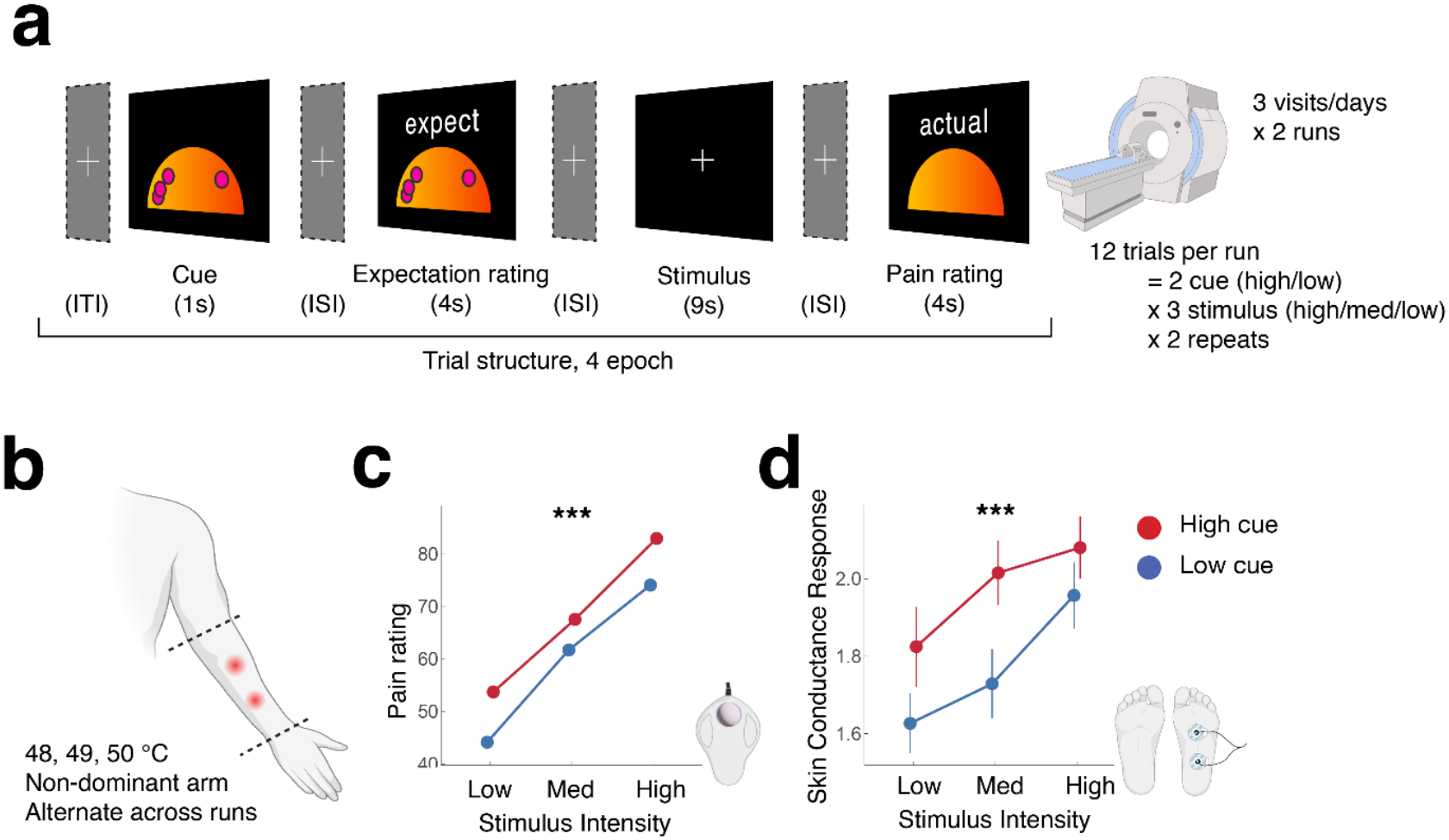
Data acquisition and trial structure, expectancy effects on subjective pain ratings and skin conductance responses. (a) Each trial consists of four epochs: cue, expectation rating, stimulus, and outcome rating. Each epoch was separated by an inter-stimulus interval (ISI) and an inter-trial interval (ITI) for every new trial. (b) We delivered stimulus to the left, non-dominant arm with three levels of painful stimulus intensity. Two sites were stimulated and alternated for every run. The sequence was counterbalanced. (c) Cue effects on subjective pain ratings (*N* = 97) were statistically significant, i.e. pain ratings were different for identical levels of stimulus intensity depending on direction of cues. (d) A subset of participants (*N* = 80) with skin conductance data show a significant cue effect, in which social suggestions of greater pain results in greater skin conductance response. Asterisks indicate levels of significance \*\*\**p* < .001.

### Autonomic skin conductance responses assimilate to predicted intensity

To test whether the cue effect, i.e. assimilation towards cues, extends to sympathetic autonomic responses, we examined skin conductance responses (SCR) as a function of cue and stimulus intensity. SCR was greater for high cues than low cues (*M* = 1.92 vs. 1.70; *β*_cue_ = 0.23 (0.04), 95% CI [0.15, 0.31], *t*(65.1) = 5.93, *p* < .001; *N* = 80; Figure 1d), indicating that SCR assimilated towards predicted intensity values. In addition, SCR increased for higher temperatures (*β*_stimlinear_ = 0.29 (0.04), 95% CI [0.21, 0.37], *t*(1362.1) = 7.08, *p* < .001). There was no significant cue× stimulus-intensity interaction (joint test of the linear and quadratic terms: *F*(2, 1362.1) = 0.45, *p* = .637). Unlike pain ratings, in a mediation analysis of cue → expectation rating → SCR, expectation did not mediate the cue effects on SCR (Path *ab* = −0.026 (0.015), *Z* = −1.81, *p* = .071; *N* = 74 with at least 10 usable trials), as trial-by-trial expectations were not significantly associated with SCR amplitude (Path *b* = −0.0020 (0.0013), *Z =* −1.62, *p* = .104).

### Stimulus intensity-independent pain signature (SIIPS-1) fMRI responses assimilate to predicted intensity

SIIPS-1 is a neuromarker trained to predict pain independent of stimulus intensity effects and nociceptive pain-related brain activity (NPS, see below), and validated across studies to track effects of perceived control^27^, expectancy^27^, and placebo analgesia^30^. These validation studies lead us to interpret SIIPS-1 as sensitive to evaluative and decision-making aspects of pain. Here, SIIPS scores were higher for high cues relative to low cues (*M* = 580.82 vs. 566.57; *β*_cue_ = 30.24 (12.15), 95% CI [6.07, 54.41], *t*(81.2) = 2.49, *p* = .015; *N* = 97; Figure 2a), thus showing assimilation to predicted intensity. In addition, SIIPS scores increased with higher temperature, displaying both linear and quadratic trends of stimulus intensity (*β*_stimlinear_ = 115.83 (13.83), 95% CI [88.72, 142.94], *t*(4910.5) = 8.38, *p* < .001; *β*_stimquadratic_ = 32.63 (12.08), 95% CI [8.95, 56.32], *t*(4908) = 2.70, *p* = .007). The cue×stimulus-intensity interaction on SIIPS scores was not significant (*F*(2, 4908.9) = 1.28, *p* = .279), consistent with additive effects of predictive cues and stimulus intensity.

**Figure 2.**
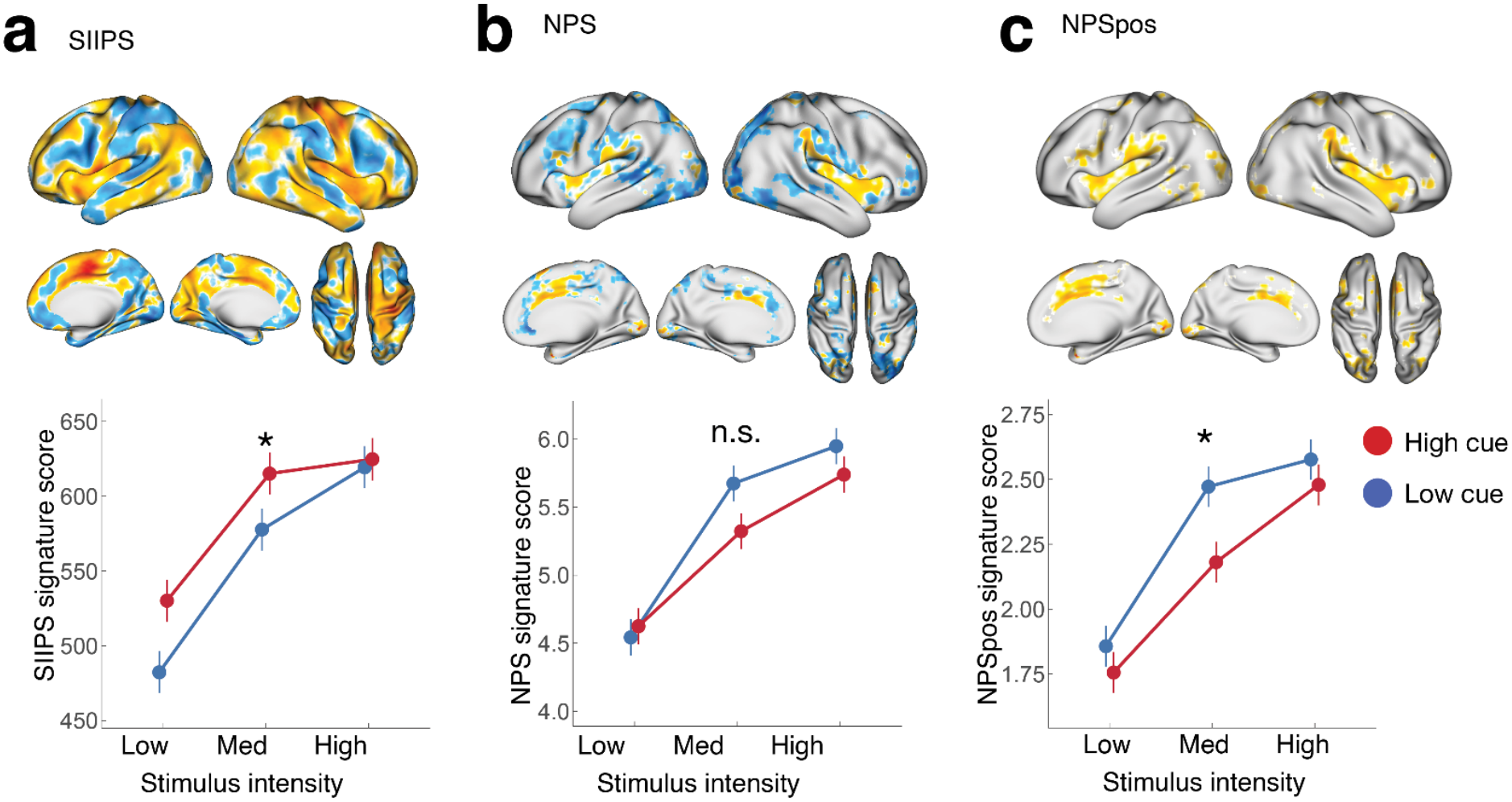
Neural signatures change as a function of cue and stimulus intensity. (a) SIIPS, the neural signature beyond nociception, reflects significant stimulus intensity effects and cue effects; scores were higher for high than low cues, assimilating with expectations. (b) NPS, the neural signature of nociceptive pain, shows only a significant stimulus intensity effect. (c) Positive weights from NPS show a significant “reverse” cue effect. All three scores increased with stimulus intensity (*p* < .001). Points: estimated means from multilevel models; error bars: within-participant standard errors. Asterisks indicate levels of significance \**p* < .05, n.s., not significant.

### The Neurologic Pain Signature nociceptive subsystem (NPSpos) tracks deviations from predictive values, showing contrastive rather than assimilative effects

Across studies, the NPS tracks subjective pain from brief noxious stimuli across stimulus types and body sites, and is not influenced by placebo effects^29^, controllability^27,55^, self-regulation^28^, or reward^56^. This prior work leads us to interpret NPS as a neuromarker related to nociceptive pain. Previous studies have separated the NPS into two subsystems^57–60^: the NPSpos increases in fMRI activity with pain and primarily includes targets of ascending nociceptive inputs (ventrolateral and medial thalamus, dpINS, aMCC), whereas the NPSneg decreases with pain and includes regions that process context and are not explicitly nociceptive (e.g., vmPFC, dlPFC, anterior temporal cortices). The NPSpos is therefore the most straightforward marker for nociceptive pain and shows the greatest separate modifiability with affective manipulations in some studies^60^. For example, NPSpos tracks painful stimulus intensity in infants, but NPSneg does not^57^. Here, as expected, NPS scores increased with stimulus intensity (*β*_stimlinear_ = 1.26 (0.13), 95% CI [1.00, 1.52], *t*(4993.1) = 9.55, *p* < .001; *N* = 97; Figure 2b). On the other hand, cues did not significantly affect NPS scores (*β*_cue_ = −0.16 (0.11), 95% CI [−0.37, 0.05], *t*(4993) = −1.48, *p* = .139). However, NPSpos scores were lower for high cues, showing contrast rather than assimilation to predicted intensity (i.e., reverse cue effects; *β*_NPSpos_cue_ = −0.163 (0.064), 95% CI [−0.289, −0.038], *t*(4989.9) = −2.56, *p* = .011; Figure 2c). NPSneg scores were lower for high stimulus intensity (*β*_NPSneg_stimlinear_ = −0.242 (0.039), 95% CI [−0.319, −0.165], *t*(88) = −6.22, *p* < .001), but were higher for high cues (*β*_NPSneg_cue_ = 0.071 (0.029), *95% CI* [0.013, 0.129], *t*(89.9) = 2.43, *p* = .017), showing contrast to predicted intensity. In sum, both subsystems showed reverse cue effects, but in opposite score directions, which may offset each other in the full NPS. The cue×stimulus-intensity interaction was non-significant for all three scores (joint test of the linear and quadratic terms; NPS: *F*(2, 4993.2) = 1.40, *p* = .247; NPSpos: *F*(2, 4989.9) = 1.00, *p* = .368; NPSneg: *F*(2, 4832.4) = 0.57, *p* = .565).

### Nociceptive and evaluative signatures show distinct responses to predictive cues

To test formally whether cue effects differed between signatures, we conducted a multilevel linear model with signature scores from SIIPS and NPS, predicted by signature type, cue, stimulus intensity, and the interaction terms. We found a significant signature×cue effect (*β*_signatureXcue_ *=* 0.101 (0.034), 95% CI [0.034, 0.167], *t*(9903) = 2.97*, p* = .003; *N* = 97): SIIPS scores increased with high cues (“assimilation”), whereas NPS scores showed significantly less (and no significant) assimilation. This dissociation should be interpreted with caution, because the interaction was not significant in a paired t-test on participant averages, which weights all participants equally regardless of their number of trials (*t*(96) = 1.49, *p* = .140).

### Nociception-related regions of interest (ROIs) activate more towards low cues

To complement tests on distributed neuromarkers, we tested activity during pain experience in individual regions of interest, specified a priori (CANlab ‘pain pathways’ ROIs available on github; see ref. 30). ROIs were chosen based on status as targets of ascending nociceptive afferents and correlations with trial-by-trial pain reports in prior studies. Of the 15 a priori nociceptive ROIs, 9 regions showed greater activation for lower cues, i.e. a significant reverse cue effect (Figure 3; Table S1). These included regions in the cortex (anterior, dorsal posterior, and mid-insula; S1 hand area, S2), thalamus (intralaminar, mediodorsal, and ventroposterior nuclei), and brainstem (rostral ventromedial medulla; RVM). The remaining six ROIs did not show significant cue effects: aMCC/mPFC and S1 foot area in the cortex; amygdala and hypothalamus; and parabrachial nucleus and PAG in the brainstem. These results demonstrate reverse cue effects in a contrastive (prediction error-like) direction rather than assimilation. To further explore this reverse cue effect, we used prediction error signals derived from a reinforcement learning model.

**Figure 3.**
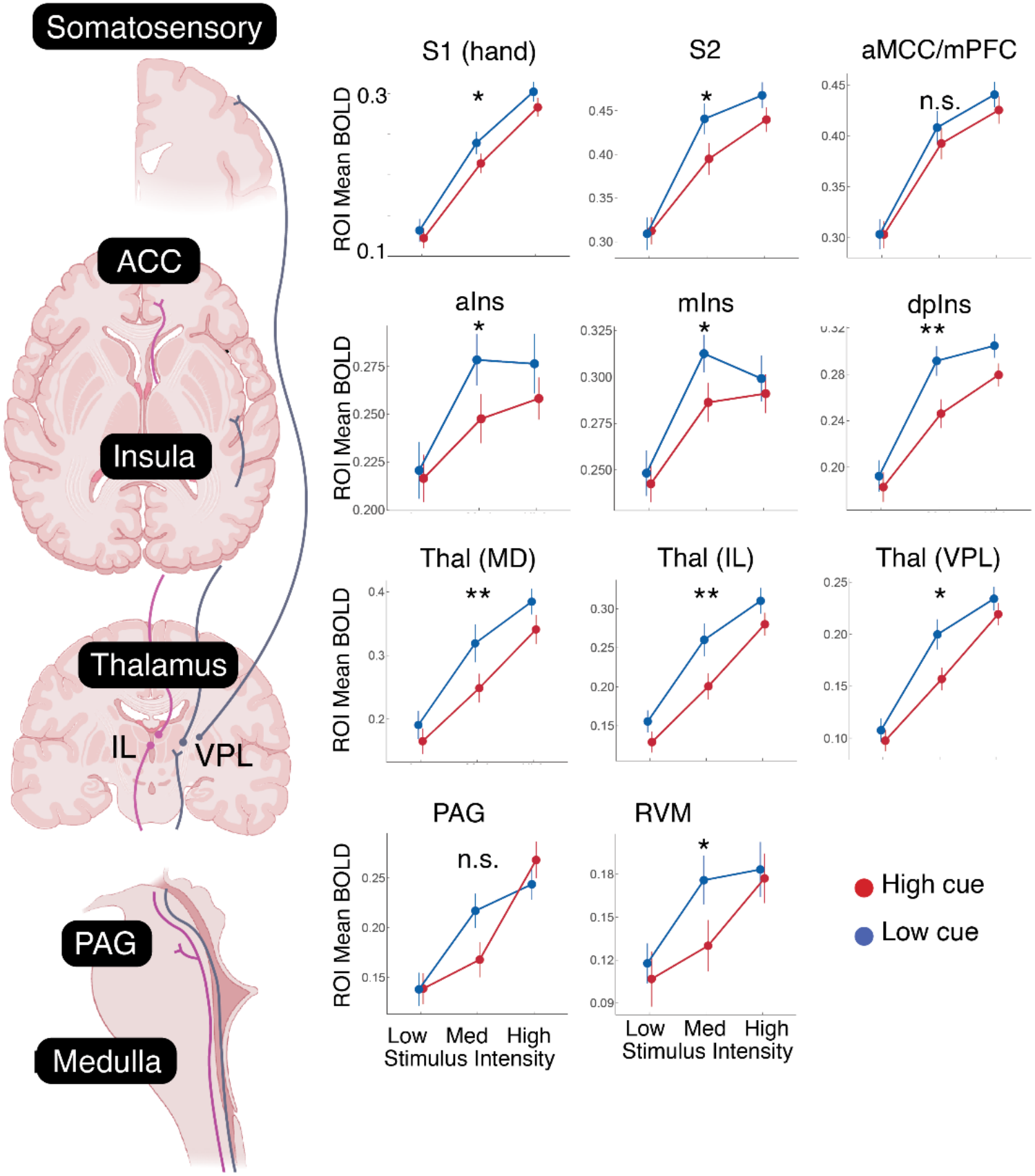
A priori nociceptive ROIs as a function of cue and stimulus intensity. The majority of pain pathway regions show reverse cue effects. Eleven of the 15 ROIs are shown; S1 foot, amygdala, hypothalamus, and parabrachial nucleus (all n.s.) are reported in Table S1. Asterisks indicate levels of significance with FDR correction across 15 ROIs: \**q* < .05, \*\**q* < .01, \*\*\**q* < .001. Region abbreviation: S1 (primary somatosensory cortex); S2 (secondary somatosensory cortex); aMCC/mPFC (anterior midcingulate cortex/medial prefrontal cortex); aIns (anterior insula); mIns (mid-insula); dpIns (dorsal posterior insula); Thal MD (medial dorsal thalamus); Thal IL (intralaminar thalamus); Thal VPL/VPM (ventral posterolateral/posteromedial thalamus); PAG (periaqueductal gray); RVM (rostral ventromedial medulla).

### NPS and NPSpos scores increase with aversive prediction errors

To investigate whether the reverse cue effects observed in pain signatures and ROIs were related to model-based prediction errors, we modeled trial-wise prediction error using a previously validated reinforcement learning model and tested whether model-estimated prediction error predicted NPS. Model-based PEs are calculated as Experienced–Predicted scores, and thus relate positively to stimulus intensity and negatively to expected intensity (and high–low cue effects) by definition^31,61^. However, they also include trial-to-trial variation related to learning over the recent stimulus history, and so provide additional information beyond the cue and stimulus intensity effects presented above. Trial-by-trial NPS scores were positively related to prediction errors (*β*_NPS_PE_ = 0.0162 (0.0023), 95% CI [0.0117, 0.0208], *t*(4958) = 6.97, *p* < .001; *N* = 92; Figure 4). PE also predicted NPSpos scores (*β*_NPSpos_PE_ = 0.0098 (0.0014), 95% CI [0.0071, 0.0125], *t*(4958) = 7.10, *p* < .001; Figure 4).

**Figure 4.**
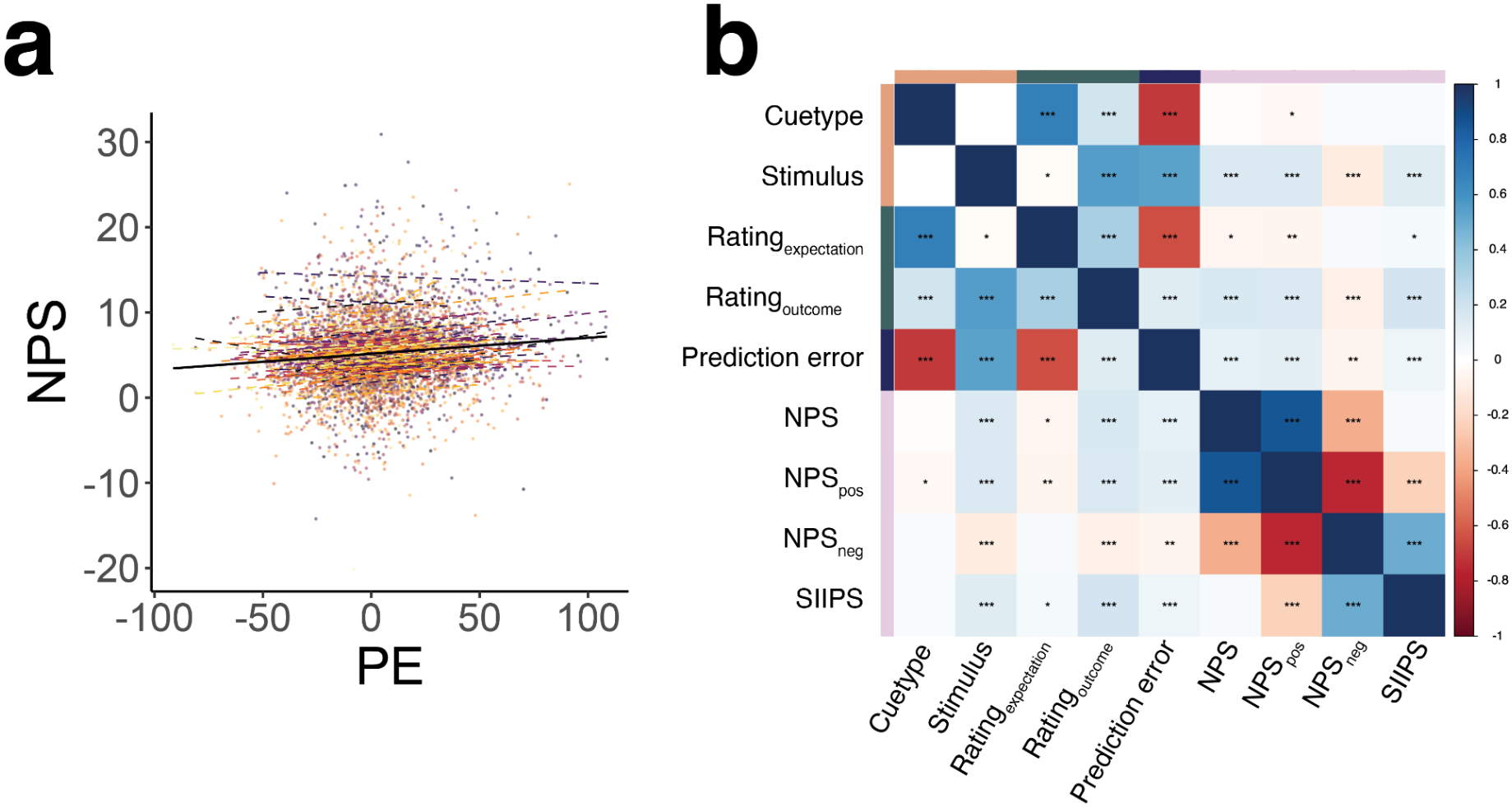
Prediction errors are associated with nociceptive brain responses. (a) Trial-level prediction errors, which were estimated using a reinforcement learning model, predict NPS scores. Each point represents a single trial, colored by participant; dashed lines represent subject-wise linear slopes. (b) Correlation matrix shows pairwise Pearson correlation across cue, stimulus intensity, subjective ratings of expectation and pain, prediction error, neural signatures of nociceptive and evaluative components. NPS correlates negatively with expectation ratings, while SIIPS is positively linked. Notably, PE correlates significantly with cue and expectation ratings in an opposing manner and positively correlates with stimulus intensity and subjective ratings. It also correlates positively with nociceptive signature NPS and evaluative signature SIIPS.

A positive relationship with PE alone does not establish a PE-like signal, because it could be driven by stimulus intensity or subjective pain. A PE-like signal should also decrease with expected pain. NPS met both criteria: it was positively linked with stimulus intensity (*β*_NPS_stimulus_ = 1.27 (0.13), 95% CI [1.01, 1.53], *t*(4898) = 9.48, *p* < .001) and outcome ratings (*β*_NPS_outcome_ = 0.0225 (0.0033), 95% CI [0.0158, 0.0291], *t*(75.4) = 6.73, *p* < .001) and negatively linked with expectation ratings (*β*_NPS_expectation_ = –0.0072 (0.0025), 95% CI [–0.0122, –0.0022], *t*(57.1) = –2.90, *p* = .005; Figure 4b). NPSpos showed the same pattern. In contrast, while SIIPS was also positively linked with PE (*β*_SIIPS_PE_ = 0.87 (0.24), 95% CI [0.39, 1.35], *t*(4945.2) = 3.55, *p* < .001), it increased with expectation ratings (*β*_SIIPS_expectation_ = 0.73 (0.27), 95% CI [0.18, 1.27], *t*(58.1) = 2.67, *p* = .010), which is inconsistent with a PE signal. These findings suggest that NPS and NPSpos, but not SIIPS, show a PE-like response, which may contribute to the reverse cue effects in NPSpos.

### Prediction error explains additional variance in NPS beyond cue and stimulus

We next asked whether prediction error explains NPS variance beyond cue and stimulus intensity. These naturally covary, as cue and stimulus intensity are major contributors to trial-by-trial prediction errors, but controlling for them allows a test of whether residual dynamic variation related to the computational model explains variance in brain activity. In a model with all three predictors, prediction error significantly predicted NPS scores at the trial level (*β*_PE_ = 0.23 (0.10), 95% CI [0.04, 0.42], *t*(4987) = 2.34, *p* = .019; *N* = 92). Stimulus intensity effects remained significant (*β*_stimlinear_ = 1.01 (0.17), 95% CI [0.67, 1.35], *t*(4958) = 5.85, *p* < .001), indicating that the positive relationship between stimulus intensity and NPS was not fully explained by prediction errors. Cue effects on NPS remained nonsignificant when including prediction error and stimulus intensity levels in the model (*β*_cue_ = 0.12 (0.16), 95% CI [−0.20, 0.43], *t*(4972) = 0.74, *p* = .459). Prediction error did not significantly predict NPSpos when controlling for cue and stimulus intensity (*β*_PE_ = 0.09 (0.06), 95% CI [−0.02, 0.20], *t*(4986) = 1.62, *p* = .106).

### NPSpos assimilates during anticipation, but reverses during stimulation, and the reversal is attenuated after controlling for anticipation

During the anticipatory cue epoch, NPSpos was higher for high cues than low cues (*M* = 3.28 vs. 1.77; *β*_NPSpos_cueepoch_ = 1.46 (0.37), 95% CI [0.73, 2.19], *t*(77.6) = 3.97, *p* < .001; *N* = 97), reflecting assimilation towards cues. However, during the stimulation epoch, the effect reversed, as reported above: NPSpos was lower for high cues than for low cues (*M* = 2.17 vs. 2.30, *β*_NPSpos_stimepoch_ = −0.163, *p* = .011).

To test whether this reversal could reflect vascular carryover, we added cue-epoch NPSpos scores as a covariate, modeling stimulation-epoch NPSpos as a function of cue and stimulus parameters. (This analysis was restricted to trials with both cue- and stimulation-epoch estimates; 9 of 5097 trials excluded). In other words, controlling for anticipatory cue epochs, do we still observe a significant contrastive cue effect during stimulation? Without the covariate, the cue effect during stimulation was significant (*β*_NPSpos_cue_ = −0.157 (0.064), 95% CI [−0.282, −0.032], *t*(4981) = −2.46, *p* = .014; *N* = 97). With the covariate, the cue effect was no longer significant (*β*_NPSpos_cue_ = −0.115 (0.063), 95% CI [−0.239, 0.009], *t*(4980) = −1.82, *p* = .069). The effect remained in the same direction, suggesting that vascular carryover effects do not fully explain the reversal—though this covariate analysis is not decisive by itself. To test this directly, we examined the temporal dynamics with an FIR model on both cue- and stimulation-epochs.

### Temporal dynamics of nociceptive ROIs and pain signatures show reverse cue effects during stimulation, but not during anticipation

To make sure the reverse cue effect was not due to HRF dynamics, we used a finite impulse response (FIR) model to examine temporal dynamics of nociceptive regions. We extracted beta coefficients within a priori nociceptive ROIs, for every TR during the cue and stimulation epochs, compared high vs. low cues, and applied cluster-based permutation to identify significant clusters across time, with FDR correction across the 15 ROIs. During the stimulation epoch, 11 of 15 ROIs showed significant clusters, all with greater responses after low cues rather than high cues (all *q* ≤ .016; Figure 5; Table S2). During the cue epoch, no ROI showed a significant cue effect after FDR correction; only S2 showed greater responses after high than low cues at the uncorrected level (*q* = .210; Figure 5; Table S2).

**Figure 5.**
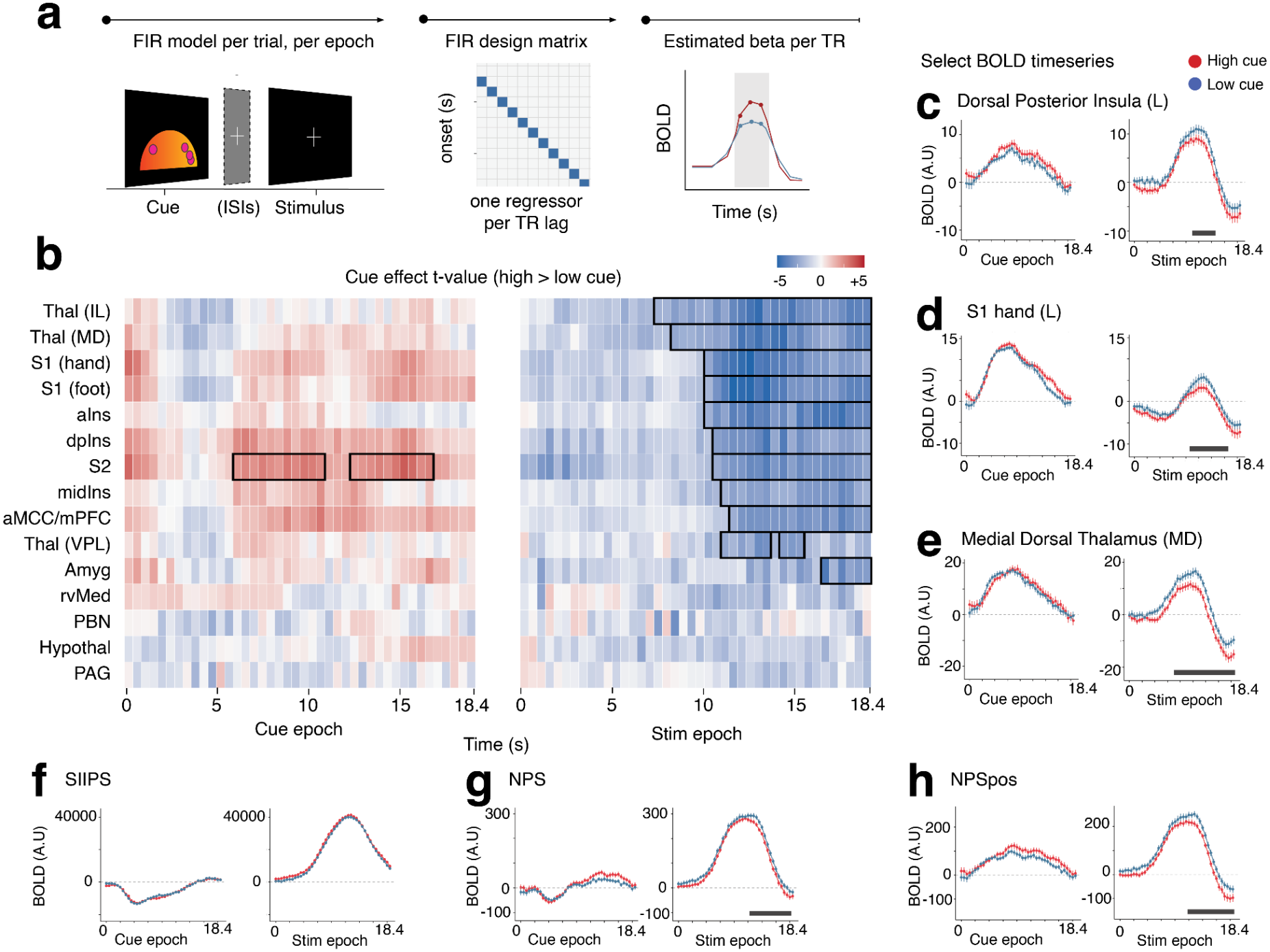
Temporal dynamics from a priori ROIs. (a) Using a finite impulse response model, we modeled 42 TRs per cue and stimulus onset across trials. (b) Cue effects are modeled over time for each pain pathway ROI. Each cell represents the signed *t*-value (high–low cue; red, high > low; blue, low > high). Black outlines represent significant clusters (*p* < .05, cluster-based permutation test), corrected across timepoints within each ROI and epoch. All 11 ROIs with stimulus-epoch clusters remained significant after FDR correction across 15 ROIs; S2 cue-epoch clusters did not (*q* = .210; Table S2). (c-h) FIR time courses for high (red) and low (blue) cues in cue and stimulus epochs: (c) left dorsal posterior insula, (d) left S1 hand area, (e) mediodorsal thalamus, (f) SIIPS, (g) NPS, and (h) NPSpos. Grey bars indicate significant clusters (*p* < .05, cluster-based permutation test). Panels c and d show the left hemisphere; panel b and Table S2 average across hemispheres. *N* = 97.

In addition, we modeled the time courses of NPS, NPSpos, and SIIPS signatures using the same FIR model, with FDR correction applied across the three signature scores. During the stimulation epoch, NPSpos and NPS responses were lower for high than low cues (NPSpos: 11.5–18.9 s, *q* = .003; NPS: 12.0–18.4 s, *q* = .003). SIIPS, however, showed no significant cluster (smallest *q* = .084). During the cue epoch, no signature showed a significant cue effect (all *q* > .12).

### SIIPS, but not NPS, mediates cue effects on pain

To test whether the neural signatures mediate cue effects on pain, we conducted multilevel mediation analysis with each signature as a mediator. SIIPS significantly mediated both the cue-to-pain (Path *ab* = 0.068 (0.023), *Z* = 3.13, *p* = .002; *N* = 96; Figure 6a; Table S3) and stimulus-intensity-to-pain relationships (Path *ab* = 0.171 (0.042), *Z* = 3.83, *p* < .001; *N* = 96). This is consistent with SIIPS responses assimilating to predicted pain values. In contrast, the NPS showed a different pattern (Figure 6b; Table S4). NPS mediated the effect of stimulus intensity on pain (Path *ab* = 0.197 (0.038), *Z* = 4.02, *p* < .001; *N* = 96), but not the effect of cue (Path *ab* = −0.032 (0.020), *Z* = −1.56, *p* = .118; *N* = 96). Notably, cues did not significantly predict NPS (Path *a* = −0.064 (0.046), *Z* = −1.32, *p* = .187) providing no evidence that NPS mediated the cue effect. Furthermore, controlling for stimulus intensity, higher expectations predicted lower NPS scores (Path *a* = −0.0042 (0.0020), *Z* = −2.13, *p* = .033), with a small negative indirect effect (Path *ab* = −0.0024 (0.0011), *Z* = −2.13, *p* = .034; *N* = 95).

**Figure 6.**
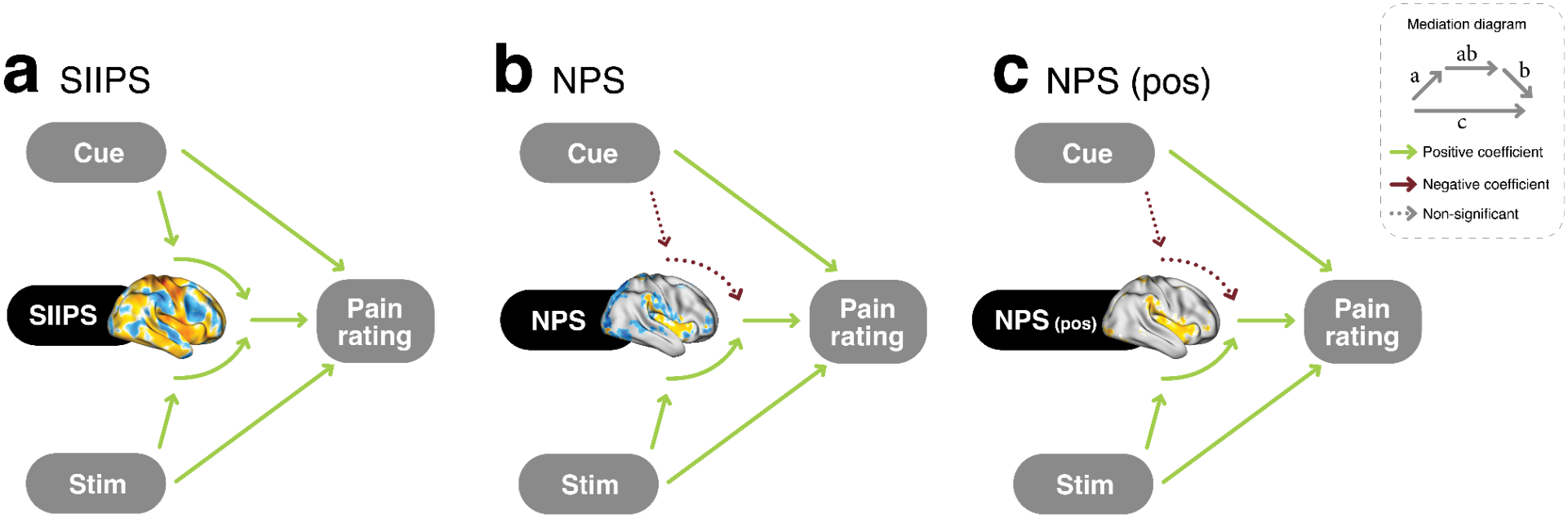
Evaluative and nociceptive signatures show distinct mediation patterns. (a) SIIPS significantly mediates both cue-to-pain and stimulus-to-pain relationships. (b) NPS significantly mediates the stimulus-to-pain relationship, but not the cue-to-pain relationship; the cue-to-NPS path and indirect effect were negative but nonsignificant. (c) Positive weights of NPS (NPSpos) show the same pattern as the full NPS: significant stimulus-to-pain, but nonsignificant cue-to-pain mediation. Solid arrows indicate significant paths (*p* < .05) and dotted arrows indicate nonsignificant paths; green indicates positive and dark red indicates negative coefficients. The SIIPS models control for NPS; the NPS and NPSpos models control for SIIPS; all models also control for the other experimental factor (cue or stimulus intensity). *N* = 96.

### A whole-brain multi-level mediation analysis provides more holistic insight into the expectancy-assimilating and contrasting effects

To identify brain regions that mediate effects of cue and stimulus intensity on pain beyond a priori regions and signatures, we conducted a voxel-wise multilevel mediation analysis (Figure 7; FDR-corrected *q* < .05, cluster extent *k* ≥ 5 voxels). As expected, in the stimulus-to-pain relationship, regions such as the somatosensory cortex, anterior cingulate cortex, brainstem, thalamus, and insular cortex were significant mediators. For the cue-to-pain relationship, right dorsal posterior insula, S2, primary motor cortex, and medial/inferior cerebellum showed significant negative indirect effects, consistent with suppression, whereas visual cortex and right cerebellar Crus II were significant positive mediators. Low cues led to greater activation than high cues in a number of regions, including dorsomedial prefrontal cortex, inferior parietal lobule/temporal parietal junction, and somatomotor regions, consistent with reverse cue effects in the nociceptive ROIs.

**Figure 7.**
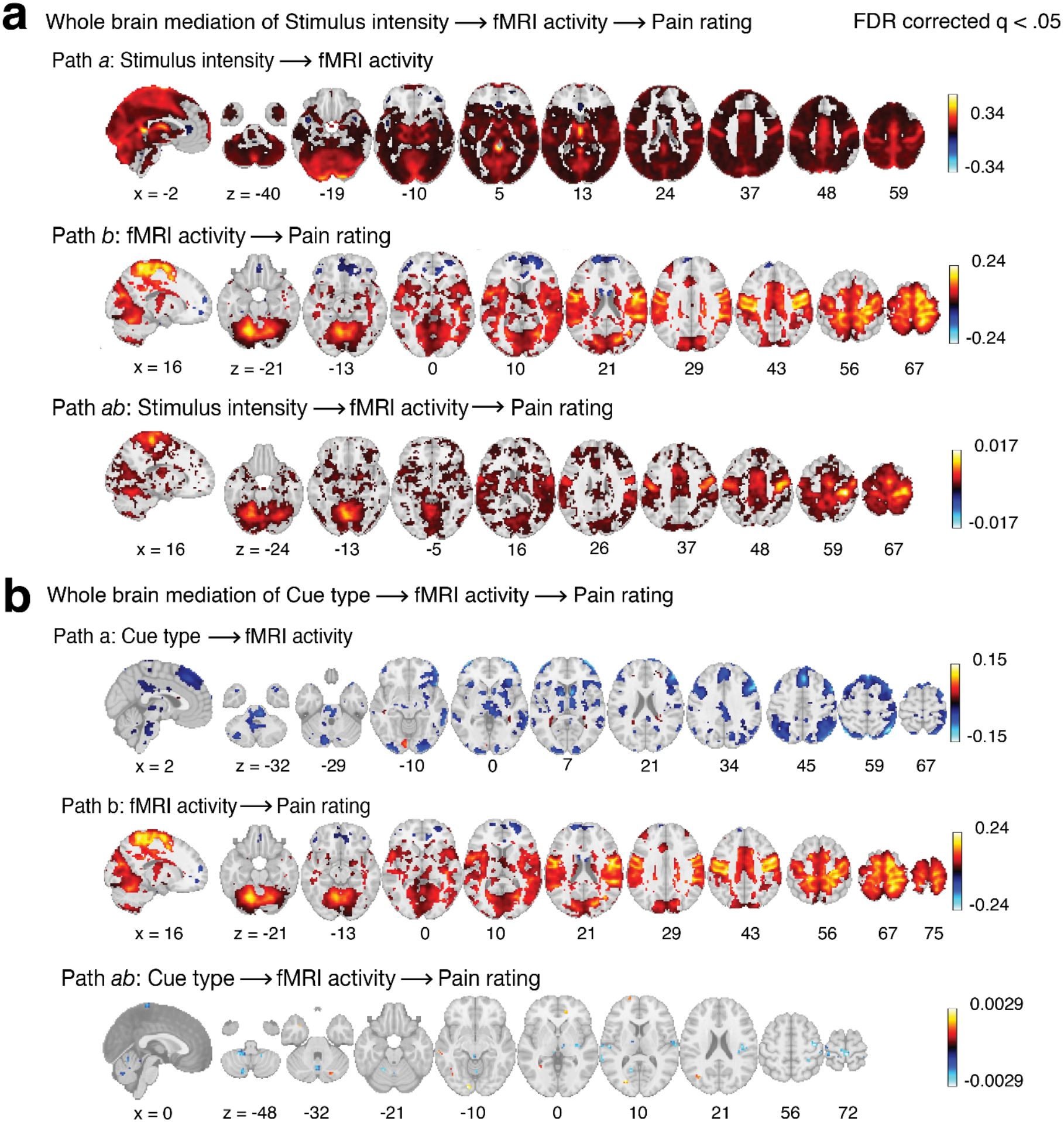
Whole brain mediation identifies divergent neural patterns for cue and stimulus effects. (a) During stimulation epoch, whole brain mediation analysis of stim-to-pain relationship finds significant mediators in the somatosensory cortices, brainstem, and insular cortex, i.e., primary regions in nociceptive processing. (b) Cue-to-pain mediators include voxels in the dorsal posterior insula. Notably, the cue-to-brain “Path a” shows lower activation for high than low cues in the dmPFC and TPJ, reflecting higher-order cognition involved in cue-based expectations. FDR-corrected, *q* <.05.

## Discussion

Predictive processing and related theories suggest that internal model-based predictions of value can have strong influences on neural processing at multiple stages along the continuum from sensation to action^1,3,62^. However, they do not specify which behavioral and internal processes show assimilation to predicted values, such that “you get the pain you expect”, and which show contrastive effects, as in prediction error signaling. Nor do they specify which types of context cues have deeper effects on perception, at lower levels of a processing hierarchy, and which affect only later stages of behavioral decision-making, at higher processing levels closer to outputs.

Subjective symptoms like pain often show assimilation^5,8,63^ (for a general principle; see 10,64), but there are strong reasons to believe that early sensory processes, including nociception, may show contrastive effects. Some reasons include (1) computationally efficient predictive coding (i.e., transmission of prediction errors^2^; and repulsive biases^65^, and (2) the engagement of preparatory opponent responses^38,39,41^.

Here, we studied how unconditioned predictive cues influenced pain perception, autonomic responses to noxious stimuli, and neuromarkers related to both nociceptive pain (the NPS and NPSpos^47^) and evaluative/decision-related aspects of pain (the SIIPS-1^27^). The cues were minimal but credible social cues, framed as ratings from previous participants. In reality, the cues were manipulated independently of the intensity of the subsequent painful stimuli, so they carried no information about stimulus intensity and were never systematically conditioned. Nonetheless, they induced strong and persistent effects on participants’ expectations, including biases in learning, which were reported in previous studies of computational learning models^66,67^.

We found substantively different effects of predictive cues on different outcome measures. As expected, cues produced robust assimilation to expected values (behavioral effects previously reported in Yazdanpanah et al., 2026^67^) which were mediated by reported pre-stimulus expectations, as in prior studies^46,54^. Skin conductance response (SCR), a measure of sympathetic autonomic arousal, and pain evaluation-related SIIPS-1 neuromarkers also showed assimilation to expectations, with SIIPS-1 scores mediating cue effects on pain, independent of nociceptive input. SIIPS-1 includes many regions not directly implicated in nociception, including dorsolateral and ventromedial prefrontal cortices (dlPFC, vmPFC), nucleus accumbens/ventral striatum, and motor cortex^68^, all of which play roles in pain modulation thought to be separable from nociception itself.

However, brain measures associated with nociception showed a different pattern of findings. The NPS showed no significant cue effect. In contrast, the most selective nociception-related neuromarker we tested (NPSpos) and nociceptive pathway-related ROIs (including the dorsal posterior, mid-, and anterior insula, S2, and lateral and medial thalamus) showed contrastive effects, i.e., repulsion from expected values. NPSpos also correlated with model-based pain prediction errors. We considered two alternative accounts of these reverse cue effects: generalized arousal and vascular carryover from anticipation. General arousal is unlikely because SCRs moved in the opposite direction. Vascular carryover may contribute, as the NPSpos cue effect was attenuated when controlling for cue-epoch activation, but is unlikely to fully explain the reversal during stimulation. In the FIR models, no ROI showed a significant cue effect during anticipation after FDR correction, whereas reverse cue effects were widespread during stimulation, with clusters beginning 7–17 s after stimulus onset; an undershoot from the preceding cues would have been expected earlier if vascular carryover were likely.

To summarize, all the effects showing assimilation to predicted values were measures of *responses* to painful events—including external behavior (self-report) and internal physiological (SCR) responses—or SIIPS neuromarkers aligned with behavior after integrating contextual factors. The effects showing contrastive, prediction error-associated effects were neuromarkers aligned with nociceptive processing (NPSpos) and nociceptive ROIs. This pattern of findings is consistent with the idea that two opposing forces are in play when participants predict upcoming pain: Evaluation/decision-related processes move towards predicted values, in accord with Bayesian accounts of perception^5,10^ and action^64^, whereas sensory processes go in the opposite direction, consistent with predictive coding in sensory representations^2,20,26^ and findings of prediction-error-related coding in insular cortex^69^. This pattern of assimilation in SIIPS-1 and null effects on NPS parallels findings from placebo studies^30,70^, which manipulate treatment expectations, as well as studies involving unconditioned social cues similar to those used here, which found no NPS cue effects and, in the more recent study, SIIPS-1 assimilation^32,44^. It is surprising, however, because cues with learned associations, from either classical conditioning or symbolic conditioning without painful outcomes, produce assimilation to predicted pain intensity in NPS and in insular and other sensory-associated areas^66,71,72^, and some studies of classically conditioned placebo and nocebo responses have produced assimilation in early nociceptive regions including the spinal cord^17,73,74^. However, in meta-analyses, NPS responses show only very weak assimilation to predicted values under placebo treatment on average^29^, and in the largest placebo study conducted to date, NPS shows no assimilation and individual pain-related regions show contrastive effects (i.e., greater activity during pain with placebo)^30^. These different patterns are not necessarily mutually exclusive. Individual differences analyses suggest that assimilation vs. contrast in nociception-related areas lies on a continuum: Strong placebo responders show reduced responses in both NPS^29,30^ and SIIPS-1^29,30^, and NPS reductions become more strongly related to placebo analgesia with conditioning^33^. Interestingly, some evidence also suggests that some individuals exhibit assimilative while others show contrastive effects in endogenous opioid responses to placebo (i.e., reduced opioids with placebo vs. control treatment^75^).

Together, these findings suggest that there are differences across paradigms and individuals in the depth of penetrance of predictive cues into sensory processing. Here, unreinforced cues—“mere suggestions”—produced clear and powerful assimilation effects on subjective experience and autonomic responses, but not on nociceptive processes, where they instead produced contrastive “reverse cue” effects. Firestone and Scholl^76^ review behavioral evidence for assimilation in perceptual judgments across many paradigms and sensory systems, and argue that there is no convincing evidence for assimilation in sensory processes based on behavior alone. While our findings are in line with this conclusion, our interpretation is not that assimilation never occurs in sensory systems, but that it (a) is opposed by contrastive effects (e.g. 26) and (b) occurs in cases and individuals where stronger (typically conditioned) associations between cues and stimuli have been formed. This interpretation accommodates the assimilative effects explained in some prior studies cited above, and interprets them as a function of stronger beliefs or conditioned associations that are reinforced and maintained independent of conscious conceptual beliefs. While beliefs and unconscious processes cannot be disentangled as causes of potential sensory assimilation here, there is ample evidence that conditioning can reinforce associations independent of expectations and beliefs, including in the isolated spinal cord^77^, hindbrain^78^, and pathways for brain control of immune responses^79,80^.

One implication of this interpretation is that reliance solely on self-reports—or even autonomic responses as a physiological proxy—may mask neural processes related to contrastive effects. These can include classical stress- and threat-induced analgesia paradigms^81–86^, prediction error-related sensory (and teaching) signals posited by efficient coding^87^ and predictive coding^1–3,24^ theories, related preparatory (‘allostatic’) processes that counteract predicted challenges to homeostasis^37,41^. For example, stress/threat analgesia is a contrastive effect in which predicted pain leads to opioid release in amygdala-PAG pathways and subsequent antinociception^88^. These effects are contrastive because predicted pain leads to suppressed nociception. These findings are partially compatible with Howard Fields’ motivation-decision model of pain^89^, which suggests that antinociception occurs under conditions when the organism must suppress pain to perform effectively (e.g., to fight, flee, or pursue a competing reward). For example, recent studies demonstrate predictive opioid-mediated analgesia when an animal is acting to escape pain^90^. However, opioid-mediated analgesia is stronger in some studies with prolonged stressors and in the absence of control^91^, suggesting other pathways may be operative as well. In addition, while robust in certain paradigms in non-human animals, threat analgesia has been notoriously difficult to demonstrate in humans when using self-reported pain as a readout: Nearly all studies of placebo, nocebo, and conditioned or unconditioned pain-predictive cues produce effects in the opposite direction, i.e., threat hyper-algesia. For example, contexts associated with exogenous morphine can elicit an endogenous opioid response through frontal-PAG pathways^92^, mimicking the exogenous drug effects in humans^18^ and mice^92^: lower pain when relief is predicted. Conversely, predictions of increased pain elicited via social observation elicit robust hyperalgesia in mice via frontal-PAG CCK-ergic pathways^93^. Together, our findings and this literature point to multiple processes associated with endogenous analgesia under both threat and relief conditions. Our findings also indicate that self-reports and autonomic readouts are not sufficient to detect opposing effects on nociceptive systems. The relevant neural representations must be identified and studied directly.

More work is needed to develop a complete account of when assimilative vs. contrastive responses will occur in different output channels (e.g., pain report, SCR, and responses in specific brain systems). Our paradigm here appeared to produce larger prediction error-related effects than previous studies of conditioned cues^66^ and others using similar unconditioned social cue paradigms^32,44^. This may relate to variations in participants’ strength of belief, which is currently difficult to measure effectively, and the degree to which participants are actively learning during fMRI scanning, which may elicit larger prediction error-related responses. Differences in assimilation vs. contrast across outcomes do, however, fit with principles of prediction and learning that form a foundation for modern predictive processing. A key unifying idea is that learning links cues with endogenous responses^38^. High (vs. low) predicted pain could simultaneously (1) increase prioritization of pain in value-based decision making, (2) increase physiological arousal, and (3) reduce nociceptive signaling to allow for effective immediate action. These effects correspond to assimilation in SIIPS-1, assimilation in SCR, and contrast in NPSpos and pain-related ROIs, respectively. Modern predictive processing accounts^1–3,24,94,95^ add layers of complexity and additional possibilities, including the potential for prediction error-related activity in nociceptive systems not due to threat analgesia but rather to direct effects of processing uncertainty when nociceptive stimuli are unexpected^26^. Future studies, perhaps using layer fMRI at 7T^25,96^, may be helpful in further dissociating these alternatives and moving us towards a comprehensive neurocognitive account of predictive influences on pain.

## Materials and Methods

### Participants

101 participants participated in the experiment across three visits, approximately one week apart. This data comes from a large-scale study^97^. All participants were healthy, had normal or corrected normal vision and hearing, and had not been diagnosed with any psychiatric or neurological disorders in the previous six months. They also did not have a history of chronic pain or recurring spontaneous pain episodes. Eligibility was verified through a general health questionnaire, a pain safety screening form, and an MRI safety screening form. In addition, individuals with self-reported chronic pain who anticipated discomfort while lying on an MRI scanner were not enrolled. Participants were recruited from the greater Upper Valley area of New Hampshire and Vermont, as well as from the Dartmouth College student body. The Institutional Review Board of Dartmouth College approved the study. All participants were right handed and provided written consent. Compensation was $10 per hour for instructional procedure sessions (i.e., tasks outside the fMRI scanner) and $25 per hour for fMRI sessions, totaling $400 upon study completion. After quality control of behavioral and fMRI data, *N* = 97 were included in the final analysis.

### Experimental Design and Stimuli

#### Experimental Design

In the fMRI study, participants performed a thermal heat task and reported ratings on expected pain and outcome pain. In each trial, participants were first exposed to a high or low cue (“cue”), then indicated expectations of the intensity of the next stimulus (“expectation rating”), received thermal stimulation (“stimulus”) and reported pain experience (“outcome rating”; Figure 1). Cues and stimuli were fully crossed: 2 cue (low/high) x 3 stimulus intensity (low/medium/high; see *Stimuli*) and sequence of cue and stimulus order were counterbalanced. Each run consisted of 12 pain trials; two runs per session; three sessions in total. In other words, a participant who fully completed the experiment would have data from a total of 72 pain trials. Delivery of each event and the jitters were pre-modeled using a genetic algorithm^98^ to maximize design efficiency and power to detect cue and stimulus effects.

#### Stimuli

Thermal stimulus was administered using a computer-controlled thermal stimulator (Medoc TSA2; Medoc) with a 16×16 mm^2^ Peltier contact thermode, delivered to the supinated nondominant, left forearm. Three stimulus intensities were delivered (low: 48°C; medium: 49°C; high: 50 °C), each with a 5-second plateau before returning to 32°C baseline. Because ramp-up and ramp-down durations varied with temperature, we used transistor-transistor logic (TTL) signals from the thermode to record a) onset of baseline, b) onset of intended temperature plateau, c) offset of intended temperature plateau, and d) return to baseline.

### Calibration and safety measures

Prior to fMRI scanning, participants completed a behavioral session to establish precise stimulation site parameters and confirm pain tolerance. First, we identified the stimulation site on the non-dominant arm by measuring the distance from elbow crease to wrist and marking points at ⅓ and ⅔ along this length. Participants then received four repetitions of each stimulus intensity (48°C, 49°C, 50 °C) and provided subjective pain ratings. This exposure familiarized participants with the stimuli. Only after confirming willingness to proceed in tandem with consent form did participants proceed to the MRI scanner.

### Behavioral data acquisition

Behavioral data was collected concurrently during the neuroimaging session, using an MR compatible trackball. Each rating was made by moving a mouse cursor along a semi-circle scale, ranging from 0 to 180°, with markers to indicate the intensity of the stimulus (“No sensation”, “Barely detectable”, “Weak”, “Moderate”, “Strong”, “Very Strong” to “Strongest sensation of any kind”). The degree of the rating, trackball trajectory, and reaction time were recorded via Psychtoolbox. Participants received instructions about the scale, delivered via a predetermined script that the research assistants read, followed by ample practice trials during the behavioral session. Because the cursor position was continuously recorded, trials without a confirming click (about 9% of pain ratings) were assigned the rating of the cursor’s final position on the trajectory. Imputed trials were removed when the cursor barely moved. The cue effect on pain was unchanged when imputed trials were not included in the model.

### Skin conductance data acquisition

Skin conductance data was collected concurrently during the neuroimaging session, with 8 mm Ag/AgCl electrodes filled with a 0.5% NaCl electrolyte gel placed on the volar surface of the left foot. Data was acquired using the Biopac MP160 system in combination with the AcqKnowledge software (Version 5.0.5) at 2000 Hz. Each stimulus event was recorded with both digital and analog channels to record the analog physiological signals from the thermal heat delivery device and the digital signals for each event that occurred on the stimulus PC. This additional feature ensured timing precision across all devices of stimulus presentation PC, fMRI scan acquisitions, and physiological signal recordings.

### fMRI data acquisition

All fMRI data were acquired on a 3T Siemens MAGNETOM Prisma MRI scanner with 32-channel parallel imaging at the Dartmouth Brain Imaging Center at Dartmouth College. Structural images were used for anatomical localization and warping to the standard Montreal Neurological Institute (MNI) space only. Functional images were acquired with a multiband EPI sequence (repetition time = 460 ms, echo time = 27.2 ms, field of view = 220 mm, multiband acceleration factor = 8, flip angle = 44°, 82×82 matrix, 2.7×2.7×2.7 mm voxels, 56 interleaved slices, phase encoding anterior to posterior). Stimulus presentation and collection of behavioral data were managed via MATLAB using the Psychophysics Toolbox extensions^99–102^.

### Analysis exclusion criteria

Behavioral data were excluded based on two main criteria: within each run, consisted of 12 trials 1) runs containing fewer than 10 trials or 2) runs with variance in ratings less than 0.1. A total of 101 participants were included based on these criteria. After considering both behavioral and fMRI single trial data (exclusion with VIF greater than 3) criteria, *N* = 97 participants were included in the final analysis. FIR time course modeling was performed with a subset of participants that had valid model estimation, all *N* = 97 participants, with runs excluded based on quality control. For the skin conductance analysis, participants were excluded due to equipment malfunction or exclusion of non-responders (determined by experimenter), the refined analysis ultimately encompassed *N* = 80.

### Behavioral data analysis

Behavioral data were analyzed using “lmer”^103^, a multilevel model implemented in R. To test for significance of cue-based expectancy effects, we model outcome rating as a function of cue and stimulus intensity levels, including the interaction term. Cue effects were determined by a significant main effect of cue in hierarchical linear modeling (Equation 1). All models began with a random intercept and uncorrelated random slopes of cue and stimulus intensity for each participant. When a fit was singular, the random slope with smallest variance was dropped and the model was refitted until it was no longer singular. Degrees of freedom for fixed effects were estimated using the Satterthwaite method.

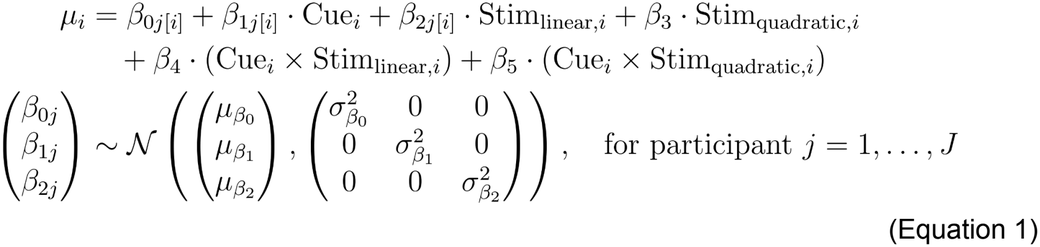

Using multilevel mediation, we also tested whether expectation ratings mediated the cue effect on pain ratings, cue → expectation rating → pain rating, controlling for stimulus intensity. We used the intersection of behavioral data and signature scores, excluding trials with signature scores more than 3 SD from the participant’s mean, with at least 10 usable trials per participant (*N* = 95). Only expectation and pain ratings confirmed with a click were used. Significance was estimated with 10,000 bootstraps.

### fMRI analysis. Preprocessing

Preprocessing was implemented using fmriprep. Preprocessing was performed using fMRIPrep 21.0.2^104^ which is based on Nipype 1.6.1^105,106^. The following description in this section is generated from the standard fMRIPrep preprocessing boilerplate text to ensure a consistent description across different processing pipelines. Preprocessing of B0 inhomogeneity mappings. A B0-nonuniformity map (or fieldmap) was estimated based on two (or more) echo-planar imaging (EPI) references with topup [FSL 6.0.5.1: 57b01774]^107^. Anatomical data preprocessing. A total of 1 T1-weighted (T1w) images were found within the input BIDS dataset.The T1-weighted (T1w) image was corrected for intensity non-uniformity (INU) with N4BiasFieldCorrection^108^, distributed with ANTs 2.3.3 [RRID: SCR_004757]^109^, and used as T1w-reference throughout the workflow. The T1w-reference was then skull-stripped with a Nipype implementation of the antsBrainExtraction.sh workflow (from ANTs), using OASIS30ANTs as target template. Brain tissue segmentation of cerebrospinal fluid (CSF), white-matter (WM) and gray-matter (GM) was performed on the brain-extracted T1w using fast [FSL 6.0.5.1: 57b01774, RRID: SCR_002823]^110^. Brain surfaces were reconstructed using recon-all [FreeSurfer 6.0.1,RRID: SCR_001847]^111^, and the brain mask estimated previously was refined with a custom variation of the method to reconcile ANTs-derived and FreeSurfer-derived segmentations of the cortical gray-matter of Mindboggle [RRID: SCR_002438]^112^. Volume-based spatial normalization to two standard spaces (MNI152NLin6Asym, MNI152NLin2009cAsym) was performed through nonlinear registration with antsRegistration (ANTs 2.3.3), using brain-extracted versions of both T1w reference and the T1w template. The following templates were selected for spatial normalization: ICBM 152 Nonlinear Asymmetrical template version 2009c [^113^RRID: SCR_008796; TemplateFlow ID: MNI152NLin2009cAsym], FSL’s MNI ICBM 152 non-linear 6th Generation Asymmetric Average Brain Stereotaxic Registration Model [^114^mni152nlin6asym, RRID: SCR_002823; TemplateFlow ID: MNI152NLin6Asym]. Functional data preprocessing. For each of the 41 BOLD runs found per participant (across all tasks and sessions), the following preprocessing was performed. First, a reference volume and its skull-stripped version were generated by aligning and averaging 1 single-band references (SBRefs). Head-motion parameters with respect to the BOLD reference (transformation matrices, and six corresponding rotation and translation parameters) are estimated before any spatiotemporal filtering using mcflirt [FSL 6.0.5.1: 57b01774]^115^. The estimated fieldmap was then aligned with rigid-registration to the target EPI (echo-planar imaging) reference run. The field coefficients were mapped on to the reference EPI using the transform. The BOLD reference was then co-registered to the T1w reference using bbregister (FreeSurfer) which implements boundary-based registration^116^. Co-registration was configured with nine degrees of freedom to account for distortions remaining in the BOLD reference. First, a reference volume and its skull-stripped version were generated using a custom methodology of fMRIPrep. Several confounding time-series were calculated based on the preprocessed BOLD: framewise displacement (FD), DVARS and three region-wise global signals. FD was computed using two formulations following Power (absolute sum of relative motions^117^) and Jenkinson (relative root mean square displacement. between affines^115^). FD and DVARS are calculated for each functional run, both using their implementations in Nipype following the definitions by Powers and colleagues^117^. The three global signals are extracted within the CSF, the WM, and the whole-brain masks. Additionally, a set of physiological regressors were extracted to allow for component-based noise correction CompCor^118^. Principal components are estimated after high-pass filtering the preprocessed BOLD time-series (using a discrete cosine filter with 128s cut-off) for the two CompCor variants: temporal (tCompCor) and anatomical (aCompCor). tCompCor components are then calculated from the top 2% variable voxels within the brain mask. For aCompCor, three probabilistic masks (CSF, WM and combined CSF+WM) are generated in anatomical space. The implementation differs from that of Behzadi et al. (2007)^118^ in that instead of eroding the masks by 2 pixels on BOLD space, the aCompCor masks are subtracted a mask of pixels that likely contain a volume fraction of GM. This mask is obtained by dilating a GM mask extracted from the FreeSurfer’s aseg segmentation, and it ensures components are not extracted from voxels containing a minimal fraction of GM. Finally, these masks are resampled into BOLD space and binarized by thresholding at 0.99 (as in the original implementation). Components are also calculated separately within the WM and CSF masks. For each CompCor decomposition, the k components with the largest singular values are retained, such that the retained components’ time series are sufficient to explain 50 percent of variance across the nuisance mask (CSF, WM, combined, or temporal). The remaining components are dropped from consideration. The head-motion estimates calculated in the correction step were also placed within the corresponding confounds file. The confound time series derived from head motion estimates and global signals were expanded with the inclusion of temporal derivatives and quadratic terms for each^119^. Frames that exceeded a threshold of 0.9 mm FD or 1.5 standardised DVARS were annotated as motion outliers. The BOLD time-series were resampled into standard space, generating a preprocessed BOLD run in MNI152NLin2009cAsym space. First, a reference volume and its skull-stripped version were generated using a custom methodology of fMRIPrep. The BOLD time-series were resampled onto the following surfaces (FreeSurfer reconstruction nomenclature): fsaverage. Grayordinates files^120^ containing 91k samples were also generated using the highest-resolution fsaverage as intermediate standardized surface space. All resamplings can be performed with a single interpolation step by composing all the pertinent transformations (i.e. head-motion transform matrices, susceptibility distortion correction when available, and co-registrations to anatomical and output spaces). Gridded (volumetric) resamplings were performed using antsApplyTransforms (ANTs), configured with Lanczos interpolation to minimize the smoothing effects of other kernels^121^. Non-gridded (surface) resamplings were performed using mri_vol2surf (FreeSurfer).

### Single trial estimation

For single trial estimation, a univariate general linear model was fitted with the Least Squares Separate approach^122^. In this model, the stimulation epoch for each trial was modeled as the primary regressor, convolved with a canonical HRF. Stimulus duration was modeled using the duration from baseline (to ramp-up) to the end of the plateau period. Concurrently, a composite regressor was constructed by combining all other regressors into a single entity: cue, expectation rating, pain stimulus trials, and pain outcome rating. Functional images were spatially smoothed (gaussian kernel FWHM = 6mm). The model also included nuisance covariates using 24 estimated head motion parameters (x, y, z, roll, pitch, yaw, and their derivatives and squared derivatives), time-series of cerebrospinal fluid masked values, motion-spikes identified via fmriprep with a framewise displacement threshold of 0.9 mm, and the six dummy regressors to account for the saturation of fMRI data acquisition, beyond DISDAQs discarded on the scanner end. A high pass filter (128 s) was applied. Estimated single trial beta maps were utilized for subsequent analyses of a) signature application and b) multilevel mediation analyses. Single trials were estimated using Nilearn (nilearn, https://doi.org/10.5281/zenodo.8397156). To eliminate unstable regressors from multicollinearity, images with variance inflation factor (VIF) > 3 were excluded from the analysis.

### Neural signature application

We applied several predefined signatures—Stimulus Intensity Independent Pain Signature-1 (SIIPS-1^27^), Neurologic Pain Signature (NPS^47^), and NPS sub-components (NPSpos and NPSneg^59,60^)—to image data to calculate pain-related signature scores. These signatures were composed of regions with predominantly positive weights (activity predicts more pain) and negative weights (activity predicts less pain). For each signature, we calculated the dot product of the vectorized NPS weight map and the single trial beta maps. This process returned one scalar score per image (condition average, single trial amplitude, or time point in FIR models, depending on the analyses). These scores, also called ‘pattern expression’ or ‘pattern responses’, represent the magnitude of the brain response in a geometric direction aligned with the signature pattern. The extracted SIIPS-1 and NPS scores are measures of brain responses linked to different aspects of pain, the SIIPS-1 primarily tracking evaluative processes beyond nociception and NPS tracking regions linked with nociceptive pain. However, NPS regions with positive weights lie primarily in ascending targets of nociceptive afferents–consistent with nociceptive pain—whereas regions with negative weights are not clearly nociceptive and likely reflect processing of context in ways that may be more indirectly related to nociception. The NPSpos and NPSneg thus further subdivide the NPS into the regions most closely associated with nociception (NPSpos) and other regions whose activation is associated with lower pain (NPSneg).

### A priori nociceptive ROI signal extraction & pain signature application

Using 15 a priori nociceptive ROIs from a conjunction of published atlases—anterior midcingulate cortex/medial prefrontal cortex, anterior insula, mid insula, dorsal posterior insula, intralaminar thalamus, ventrolateral and medial thalamus, periaqueductal gray (PAG), primary somatosensory cortex (S1 hand, foot) secondary somatosensory cortex (S2), rostral ventral medulla (RVM), and parabrachial nucleus—we calculated the average BOLD activation in each of these ROIs per single trial. These regions were selected due to their roles in nociceptive pain: including the dorsal posterior insula^123^, ventrolateral and medial thalamus^124^, anterior midcingulate^125,126^, periaqueductal gray^127^, hypothalamus, amygdala^128^, and mid-insula^129^. This process results in one value per image for each ROI and allows for dimension reduction while accounting for variability across trials. Given the heavy implication of these regions in nociceptive processes, the ROI values are indicative of nociceptive activation. These regions are defined in an open-source repository (github.com/canlab/Neuroimaging_Pattern_Masks/tree/master/Atlases_and_parcellations/2019_Wager_pain_pathways). Each ROI beta weight was modeled as a function of cue and stimulus parameters, with FDR correction accounting for multiple tests across ROIs.

### Reinforcement learning model

We implemented a reinforcement learning model to further investigate prediction-error-like signals reflected in the nociceptive neural components of pain processing. The computational model^66^ captures perception of pain and trial-by-trial dynamics of expectation learning. The trial-wise perception of pain (*Outcome*(*t*)) is a weighted combination of the stimulus intensity (*stimulus*(*t*)) and the cue-dependent expectation of pain 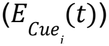 in that trial (Equation 2). Because the stimulus intensity is combined with the subjective reports of expectation which have different scales across participants, we used a subject-dependent stimulus intensity for each participant. Specifically, for each stimulus intensity level (low, medium, high), we calculated the average pain ratings corresponding to that stimulus intensity level so that expectation ratings and stimulus intensity are on the same scale. Cue-dependent expectations are updated by a simple reinforcement learning delta rule (Equation 4). α is the learning rate and δ(*t*) is the prediction error in each trial. The prediction error is calculated by subtracting the expectation from the perception of pain (Equation 3). Thus, there is a short-circuited learning mechanism as the perception is a combination of expectation and stimulus intensity itself^66,67^. The model incorporates confirmation bias in learning (Equation 5), i.e., learning more from the prediction errors that are aligned with the cue (if δ(*t*) > 0 & *Cue* = *high* or δ(*t*) < 0 & *Cue* = *low* ), and learning less from the prediction errors that are not aligned with the cue (if δ(*t*) < 0 & *Cue* = *high* or δ(*t*) > 0 & *Cue* = *low* ).

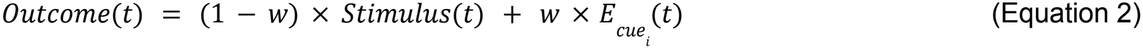

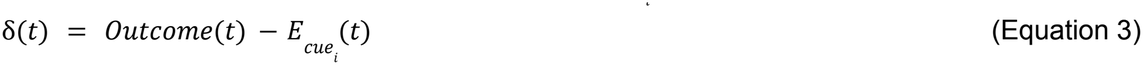

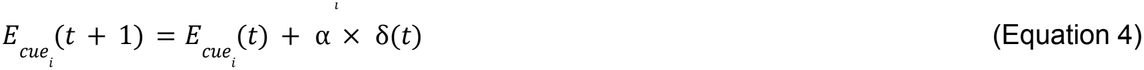

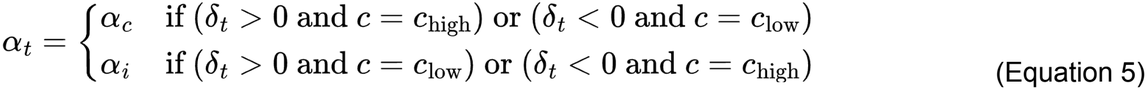

We used the prediction errors estimated in this model, to explore the correlation between the prediction error and nociceptive NPS scores (see *Multilevel modeling of extracted pain signatures*). The fitting procedure was done by maximum likelihood estimation with a joint log likelihood function of perceptual and expectation ratings (Equation 6). We used the fmincon function in MATLAB 2022b with 20 runs to reduce the possibility of getting stuck in the local minimum. The likelihood for each of the ratings is calculated as in Equation 7. *x* is the subjective rating of the participant at each trial, µ is the model estimation, and σ captures the error in subjective reports and is a parameter to be fitted.

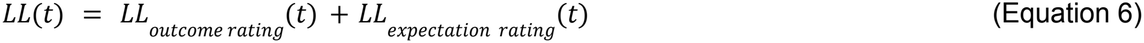

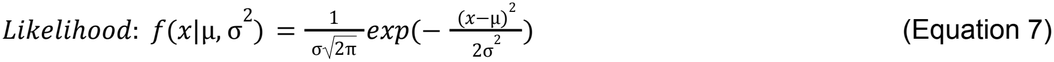

### Multilevel modeling of extracted pain signatures

Extracted fMRI data were analyzed using “lmer”^103^, a multilevel model implemented in R. Unless noted otherwise, participants were modeled as units of analysis, while allowing for random intercepts and uncorrelated random slopes of cue and stimulus intensity to be fitted. When a fit was singular, the random slope with smallest variance was removed and the model was refitted until it was no longer singular. Degrees of freedom for fixed effects were estimated using the Satterthwaite method.

#### Cue and stimulus effects on signatures

To test for cue-based expectancy effects, SIIPS, NPS, NPSpos, and NPSneg scores were each modeled as a function of cue, stimulus intensity, and their interaction. Cue effects indicated that signature responses differed between high and low cues.

#### Differences in cue effects between signatures

To test whether the cue effects differed between neuromarkers, NPS and SIIPS scores were z-scored and entered into a single multilevel model with fixed effects of signature, cue, stimulus intensity, and the signature×cue and signature× stimulus-intensity interactions. The model included random intercepts for participants and random intercepts for signatures nested within participants, and a by-participant random slope for cue.

#### Prediction error-like responses

To test whether the neuromarker scores showed a prediction error-like pattern, we modeled signature scores as a function of stimulus intensity, pain outcome ratings, expectation ratings, and prediction error (see *Reinforcement learning model*) each in a separate model, with ratings centered within participants. These analyses included the 92 participants with prediction error estimates.

#### Prediction error beyond cue and stimulus

In the same participants, NPS was modeled as a function of *Z-*scored prediction error, with cue and stimulus intensity as covariates in a single model.

#### Anticipatory cue effects and carryover

NPSpos scores from the anticipatory cue epoch were modeled as a function of cue. To test for carry over, stimulation-epoch NPSpos was modeled as a function of cue, stimulus intensity, the interaction, both with and without cue-epoch NPSpos as a covariate.

### Multilevel mediation of whole brain voxels

To investigate brain regions mediating the effects of cue and stimulus intensity on pain, we conducted a whole-brain multilevel mediation analysis^6,130^ using the CANlab Mediation toolbox (https://github.com/canlab/MediationToolbox). We tested two mediation analyses: 1) cue → whole brain → pain rating and 2) stimulus intensity → whole brain → pain rating. Each mediation model estimated three standard paths. For example, for the cue → brain → pain model: 1) Path *a*: the effect of predictor “cue” on brain activation, 2) Path *b*: the effect of brain activation on pain ratings, controlling for cue, and 3) Path *ab*: the mediation effect, i.e., the indirect effect of cue on pain ratings through brain activation. In addition, for each model, we included the other experimental variable as a covariate, so that the cue model controlled for stimulus intensity, and vice versa. The multilevel approach estimates both within- and between-subject variability: parameters were estimated within subjects across trials (level 1), and then aggregated at the group level (level 2), with statistical significance using bootstrap resampling (1,000 iterations). Results were FDR-corrected at *q* < .05, with a cluster extent of *k* ≥ 5 voxels. Because the whole-brain mediation did not require signature scores, it included two participants without stimulus-epoch NPS scores (cue model; *N* = 99). One participant, who had a single usable pain run (12 trials), was not included in the stimulus-intensity model (*N* = 98). We hypothesized that cue effects would be mediated by evaluative patterns (e.g., vmPFC, NAcc) for the cue → whole brain → pain rating model, while stimulus intensity effects would be mediated by nociceptive patterns, such as the insula, thalamus, and periaqueductal gray.

### Multilevel mediation of neural signatures

To investigate whether nociceptive or evaluative pathways mediate the relationship of cues, stimulus intensity, expectations, and prediction errors on subjective pain, we conducted a multilevel mediation analysis^6,131^ on NPS and SIIPS as mediators. For each neural signature, we test four models: 1) cue → signature → pain rating, 2) stimulus intensity → signature → pain rating, 3) expectation rating → signature → pain rating, and 4) prediction error → signature → pain rating. The prediction error model was added after observing the reduced activation for high vs. low cues in the cue → brain → pain mediation, in tandem with the correlation between NPS and prediction error.

We hypothesized that NPS, the nociceptive signature, would mediate stimulus intensity, whereas SIIPS, the pain evaluative signature, would mediate both intensity and cue effects.

Each signature model included the other signature as a covariate (NPS for SIIPS mediation models; SIIPS for NPS mediation models). Cue and expectation models also controlled for stimulus intensity and stimulus intensity models controlled for cue. Prediction error models only controlled for the other signature, because prediction error is partly determined by cue and stimulus intensity. Trials with signature scores that deviated more than 3 *SD* from participant’s mean were excluded, as were participants with fewer than 10 remaining trials (*N* = 96 for cue and stimulus as predictors; *N* = 95 for expectation models; *N* = 91 for prediction error as predictor). Only pain ratings confirmed with a click were used. Significance was estimated with 10,000 bootstraps.

### Skin conductance preprocessing

A total of 80 out of 97 participants had usable skin conductance data. Recordings were split into runs using the scanner pulse channel. Expert neurophysiologists examined the run-wise signals to identify “non-responsive” runs (253 of 395 pain runs rated usable). Each skin conductance run was downsampled to 25 Hz for general linear models (GLM) and was preprocessed with the following steps. First, to eliminate non-physiological fluctuations from the signals, we applied a second-order Butterworth band-pass filter with cutoff frequencies of 0.01 and 2 Hz. This lower cutoff was used to remove slow drifts, identified by calculating the cumulative sum of the power spectrum density function from high cue and low cue trials. The 5% threshold determined the optimal cutoff for this process. For handling outliers, deviations more than 5 median absolute deviations (MAD) from the run median were treated as outliers, removed, and replaced via linear interpolation. Each run was scaled by its standard deviation to account for between-participant differences in response amplitude. No trial-wise baseline correction was applied.

### Skin conductance analysis

Using a GLM approach, the stimulation epoch skin conductance response (SCR) was modeled as a function of cue (high/low) and stimulus intensity (high/med/low) levels, using six regressors, each a boxcar spanning each stimulus epoch’s duration (∼9s). In addition, covariates were included: cue epoch cue levels, expectation rating and pain rating onsets. Each regressor was convolved with a canonical skin conductance response function from PsPM^132^. This convolved signal served as a model design vector, fed into a linear regression pipeline for parameter estimation. The intertrial interval was modeled as an implicit baseline. Collinearity was low (median variance inflation factor < 1.6 for every regressor; maximum across runs = 1.88). These coefficients were subsequently utilized in a hierarchical linear model framework, aimed at identifying group average differences across cue and intensity levels of skin conductance signals.

Using multilevel mediation, we tested whether expectation ratings mediated the cue effect on skin conductance, cue → expectation rating → single-trial SCR, controlling for stimulus intensity (*N* = 74 with at least 10 usable trials). The 3 *SD* exclusion was not applied for the SCR model.

### Finite impulse response modeling

To test whether the reverse cue expectancy effects in nociceptive regions was a function of delayed hemodynamic response, we model both cue-anticipatory and stimulus-delivery epochs using a finite impulse response model^133,134^. This data-driven approach makes no assumptions about the shape of the hemodynamic response and estimates beta weights per TR.

For each ROI from the pain pathway clusters, the FIR model was fit using a TR of 0.46 seconds, and a response window of 20 seconds (42 TRs). We use a standard FIR, not a smooth version, and make no assumptions of what the HRF shape looks like. Nine regressors were estimated in the design matrix: (1) high cue during cue epoch, (2) low cue during cue epoch, (3) high stim preceded by high cue during stimulation epoch, (4) high stim preceded by low cue during stimulation epoch, (5) medium stim preceded by high cue during stimulation epoch (6) medium stim preceded by low cue during stimulation epoch (7) low stim preceded by high cue during stimulation epoch (8) low stim preceded by low cue during stimulation epoch, and (9) rating epoch. The model produced a vector of 9×42 estimates per run per ROI, which were then aggregated to the run-wise and subject-wise level for group-level statistics (*N* = 97; flagged runs excluded).

To test for cue effects over time, we compared the high vs. low cues at each TR with a repeated measures *F*-test, separately for cue and stimulus epochs, using a cluster-based permutation test. Clusters were defined if at least two consecutive TRs had a *p* < .05, using a cluster mass as the sum of their *F*-values. Significance was determined against the maximum cluster *F* mass from 5000 permutations of cue labels within participants. To correct for multiple comparisons, we applied FDR correction within each epoch across the 15 ROIS, and separately across the three signature scores.

## Additional information Acknowledgements

This research was supported by the National Institute of Mental Health (NIH R37 MH076136 to T.D.W.) and the National Institute of Biomedical Imaging and Bioengineering (NIBIB R01 EB026549 to M.A.L. and T.D.W.), and the Presidential Cluster on Neural Code at Dartmouth College. We thank Elizabeth C. Tremmel for helpful comments on the manuscript, Terry J. Sackett and Courtney Rogers for the technical support as part of Dartmouth’s Brain Imaging Center (DBIC), and the data collection team that produced the openly shared dataset utilized in this manuscript.

## CRediT authorship contribution statement

H.J.: Conceptualization, Methodology, Data curation, Investigation, Analysis, Writing–original draft and review, Project administration. A.Y.: Analysis, Writing–Review & Editing; L.J.C.: Writing Supervision; I.N.: Data curation, Analysis, Writing–Review & Editing P.S.: Data curation, Writing–Review & Editing; M.A.L.: Supervision, Resources, Funding acquisition; A.S.: Analysis, Writing, Supervision; T.D.W.: Conceptualization, Methodology, Investigation, Analysis, Writing–original draft and review, Supervision, Project administration, Resources, Funding acquisition.

## Declaration of competing interest

The authors declare that they have no known competing financial interests or personal relationships that could have appeared to influence the work reported in this paper.

## Ethics approval and consent to participate

All participants provided written consent. For each visit, we reconsented for extra precaution. This study was approved by the Institutional Review Board of Dartmouth College.

## Consent for publication

All participants consented to open data sharing under the condition of anonymity.

## Data availability

Jung, H., Amini, M., Hunt, B.J. et al. Spacetop: A multimodal fMRI dataset unifying naturalistic processes with a rich array of experimental tasks. Sci Data 12, 1465 (2025). https://doi.org/10.1038/s41597-025-05154-x

## Code availability

Code will be made publicly available on GitHub upon publication.

## Supplemental information

### Cues are perceived as intended, establishing manipulation checks

We examined the expectation ratings according to cue type, to establish that participants perceived high cues and low cues as intended. The cues consisted of ten data points displayed on the semi-circle ratings scale—one should expect to see a difference in average ratings based on cue levels. The analysis confirms our manipulation: pain expectation ratings were higher for high cues than low cues (*M* = 76.92 vs. 41.86; *β*_cue_ = 34.92 (2.14), 95% CI [30.72, 39.12], *t*(95.68) = 16.30, *p* < .001). These findings affirmed that the level of cues are perceived differently, as intended.

### Cue effects and stimulus effects from univariate analysis

From the univariate analysis modeling cue and stimulation epoch, both cue effects and stimulus intensity effects are modeled (Figure S1).

**Figure S1.**
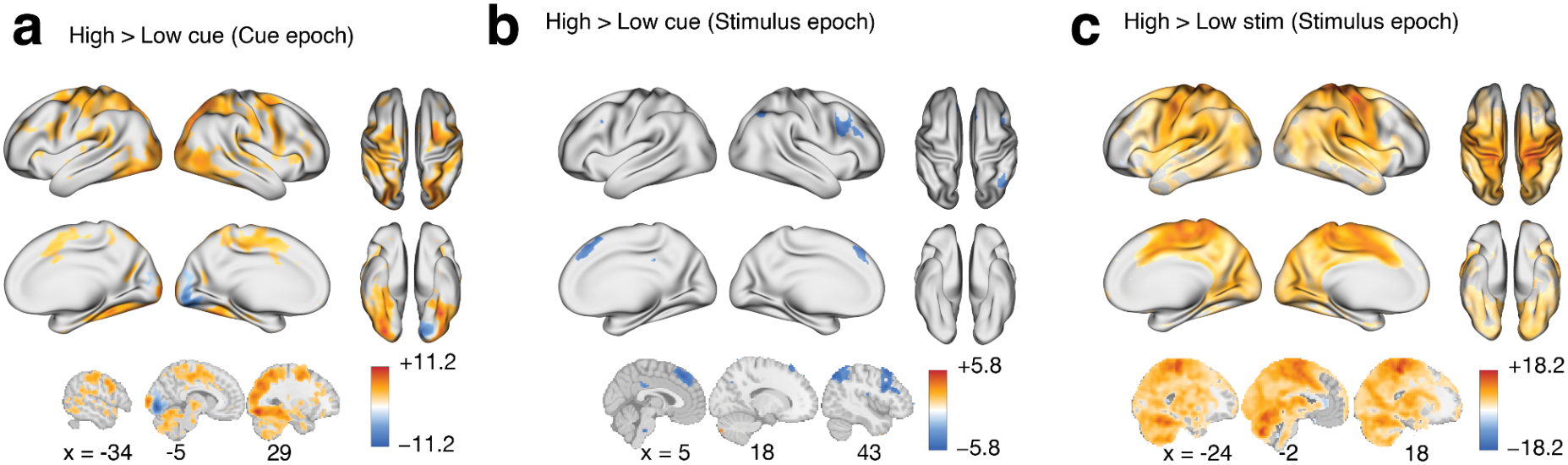
Univariate analyses of cue effects reverse from cue epoch to stimulation epoch. (a) During the cue epoch, high cues led to greater activation than low cues, including in somatosensory and visual cortex. (b) During the stimulation epoch, high cues elicited lower activation than low cues, including prefrontal and parietal cortex. (c) Higher stimulus intensity led to greater activation in somatosensory, anterior cingulate cortex, and dorsal posterior insula. Maps show group level one-sample *t*-tests on L2-normalized first-level contrasts, FDR-corrected at *q* < .05. *N* = 85 (91 participants with first level models, 6 multivariate outlier participants removed). Color bars are scaled to each maps’ maximum *t*-value.

**Table S1.**
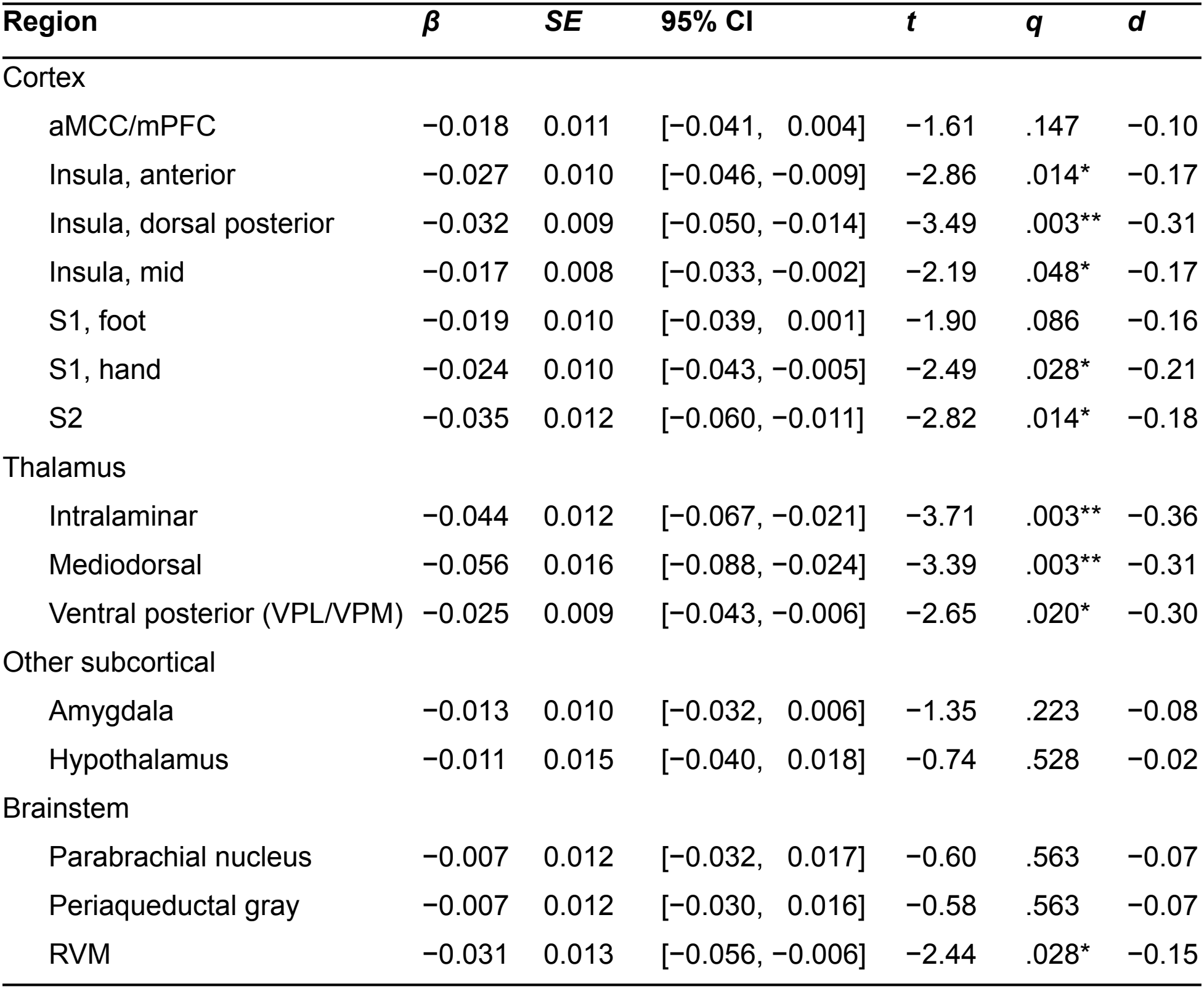
Most nociceptive ROIs show greater activation for low than high cues. Cue effects (high–low) during stimulation, grouped by anatomical region (*N* = 97). Negative values indicate greater BOLD activation following low cues. *q-*values are FDR corrected across 15 ROIs (\**q* < .05, \*\**q* < .01). Β, multilevel model estimate; d, participant-level effect size; aMCC/mPFC, anterior midcingulate cortex/medial prefrontal cortex; S1, primary somatosensory cortex; S2, secondary somatosensory cortex; VPL/VPM, ventral posterolateral/ventral posteromedial nuclei; RVM, rostral ventromedial medulla.

**Table S2.** Nociceptive ROIs and NPS time series show reverse cue effects during stimulation. Cue and stimulation epoch time series were modeled with FIR models, with cluster-based permutation tests to determine significant time clusters (high vs. low cue; *N* = 97). *p*-values are cluster-level, corrected across timepoints; *q*-values are FDR-corrected within each epoch across the 15 ROIs or three signatures, using the smallest cluster *p*-value for each ROI or signature (\**q* < .05, \*\**q* < .01, \*\*\**q* < .001); *q* is therefore shown once per region. Dashes indicate that no cluster was formed, or, for a region’s second cluster, that *q* is given in the row above. In the cue epoch, only S2 had significant time clusters at *p* < .05, but did not survive FDR correction. Intervals are in seconds from cue or stimulus onset. ROI time courses are averaged across hemispheres. ROI abbreviations are in Table S1.

| **Region** | **Interval (s)** | **Cluster mass** | ***p*** | ***q*** |
|---|---|---|---|---|
| Cue epoch (high > low) |  |  |  |  |
| S2 | 6.0–10.6 | 71.8 | .014 | .210 |
|  | 12.4–16.6 | 72.4 | .014 | — |
| Stimulus epoch (low > high) |  |  |  |  |
| *ROIs* |  |  |  |  |
| aMCC/mPFC | 11.5–18.9 | 159.9 | .002 | .004** |
| Insula, anterior | 10.1–18.9 | 250.8 | < .001 | < .001*** |
| Insula, dorsal posterior | 10.6–18.9 | 166.9 | .001 | .003** |
| Insula, mid | 11.0–18.9 | 130.4 | .002 | .003 ** |
| S1, foot | 10.1–18.9 | 267.1 | < .001 | < .001*** |
| S1, hand | 10.1–18.9 | 241.0 | < .001 | .001** |
| S2 | 10.6–18.9 | 182.3 | .002 | .003** |
| Thalamus, intralaminar | 7.4–18.9 | 275.4 | < .001 | < .001*** |
| Thalamus, mediodorsal | 8.3–18.9 | 246.5 | < .001 | < .001*** |
| Thalamus, VPL/VPM | 11.0–13.3 | 43.1 | .012 | .016* |
|  | 14.3–15.2 | 23.8 | .049 | — |
| Amygdala | 16.6–18.9 | 56.0 | .008 | .013* |
| Hypothalamus | n.s. | — | — | — |
| Parabrachial nucleus | n.s. | — | — | — |
| PAG | n.s. | — | — | — |
| RVM | 10.6–11.0 | 11.5 | .097 | .121 |
| *Signatures* |  |  |  |  |
| NPSpos | 11.5–18.9 | 179.5 | .001 | .003** |
| NPS | 12.0–18.4 | 119.9 | .002 | .003** |
| SIIPS (high > low) | 17.5–18.9 | 24.3 | .084 | .084 |

**Table S3.**
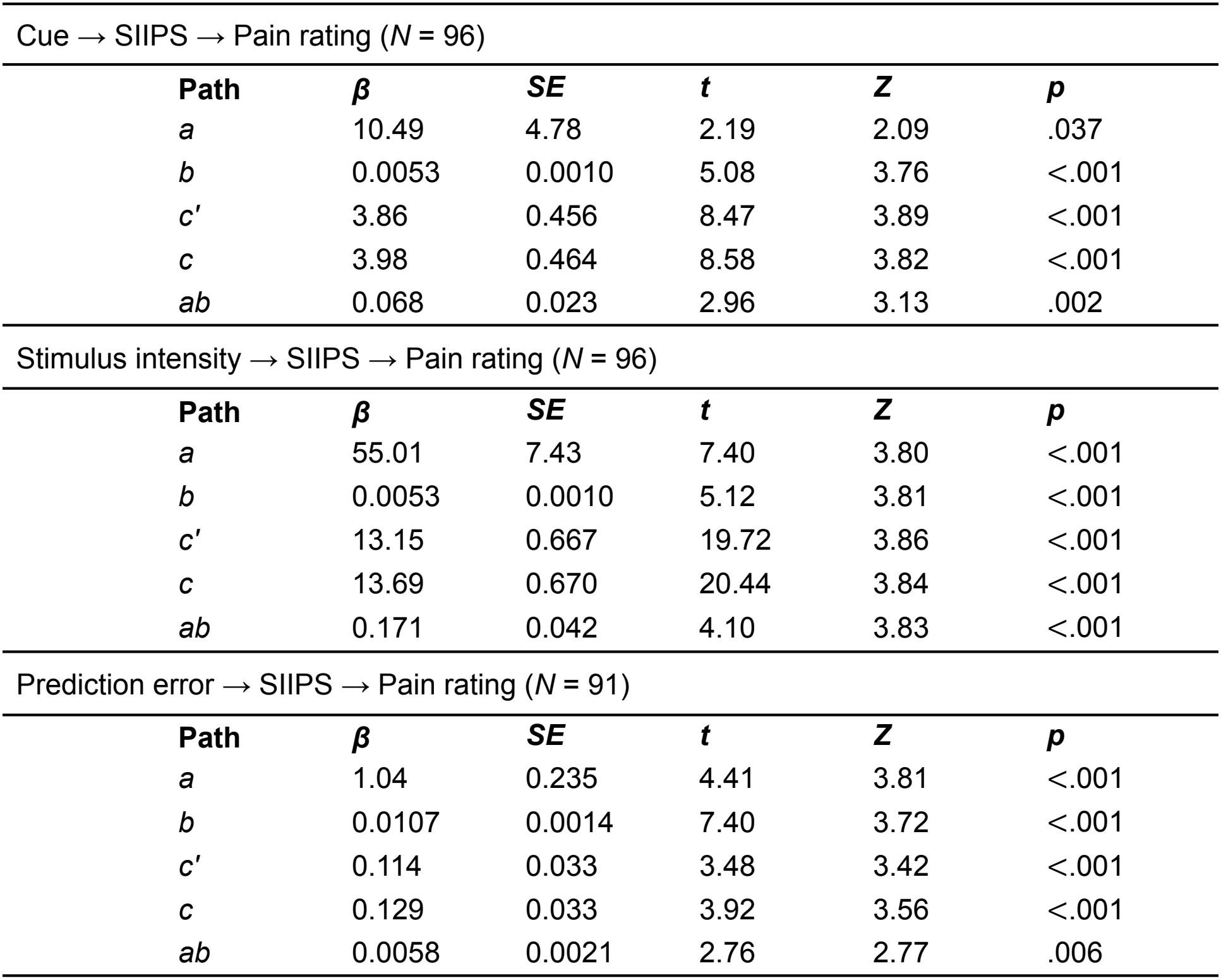
SIIPS as a mediator of cue-to-pain and stimulus-to-pain relationship. Using multilevel mediation, SIIPS serves as a mediator for three different relationships: cue-to-pain, and stimulus-to-pain, and prediction-error-to-pain rating. SIIPS signatures assimilate with cues and significantly mediate the path from cue to pain ratings. SIIPS signature increases as a function of stimulus intensity and significantly mediates the path from intensity to pain ratings. Lastly, prediction errors positively affect pain ratings and SIIPS significantly mediates this relationship. NPS is modeled as a covariate for all three mediation analyses.

**Table S4.** NPS mediates stimulus effects and prediction errors to pain. Using multilevel mediation, NPS emerges as a significant mediator for the stimulus-to-pain and prediction error-to-pain relationship. On the other hand, the mediation effect of NPS on other paths—specifically the cue-to-pain—does not reach statistical significance. This pattern suggests that NPS tracks stimulus intensity and expectancy violation, rather than assimilating to expectations themselves. SIIPS is modeled as a covariate for all three mediation analyses.

| Cue → NPS → Pain rating (*N* = 96) |  |  |  |  |  |  |
|  | **Path** | ***β*** | ***SE*** | ***t*** | ***Z*** | ***p*** |
|---|---|---|---|---|---|---|
|  | *a* | −0.064 | 0.046 | −1.40 | −1.32 | .187 |
|  | *b* | 0.519 | 0.091 | 5.68 | 3.52 | < .001 |
|  | *c'* | 3.86 | 0.453 | 8.52 | 3.88 | < .001 |
|  | *c* | 3.86 | 0.445 | 8.66 | 3.86 | < .001 |
|  | *ab* | −0.032 | 0.020 | −1.61 | −1.56 | .118 |
| Stimulus intensity → NPS → Pain rating (*N* = 96) |  |  |  |  |  |  |
|  | **Path** | ***β*** | ***SE*** | ***t*** | ***Z*** | ***p*** |
|  | *a* | 0.475 | 0.058 | 8.13 | 3.82 | < .001 |
|  | *b* | 0.519 | 0.090 | 5.76 | 3.56 | < .001 |
|  | *c'* | 13.15 | 0.663 | 19.83 | 3.83 | < .001 |
|  | *c* | 13.53 | 0.666 | 20.30 | 3.82 | < .001 |
|  | *ab* | 0.197 | 0.038 | 5.19 | 4.02 | < .001 |
| Prediction error → NPS → Pain rating (*N* = 91) |  |  |  |  |  |  |
|  | **Path** | ***β*** | ***SE*** | ***t*** | ***Z*** | ***p*** |
|  | *a* | 0.0134 | 0.0022 | 6.18 | 3.96 | < .001 |
|  | *b* | 0.835 | 0.119 | 7.01 | 3.63 | < .001 |
|  | *c'* | 0.114 | 0.033 | 3.46 | 3.17 | .002 |
|  | *c* | 0.127 | 0.034 | 3.79 | 3.55 | < .001 |
|  | *ab* | 0.0087 | 0.0019 | 4.60 | 3.77 | < .001 |

## Notes

https://openneuro.org/datasets/ds005256/versions/1.1.0

### Competing Interest Statement

The authors have declared no competing interest.

